# Dissociation of correlative and causal brain-wide interactions with a multiscale read-write system

**DOI:** 10.64898/2026.12.21.775867

**Authors:** Anna J. Li, Pascha Matveev, Zhiwen Ye, Alexander E. Ladd, Anna J. Bowen, Ximena Opitz-Araya, Jonathan T. Ting, Nicholas A. Steinmetz

**Affiliations:** Department of Neurobiology and Biophysics, University of Washington, Seattle, WA, USA; Allen Institute for Brain Science, Seattle, WA, USA

## Abstract

Dynamics of activity across the cerebral cortex at the mesoscopic scale, which reflect coordinated fluctuations of local populations of neurons, are essential to perception and cognition and relevant to computations like sensorimotor integration and goal-directed task engagement. However, understanding direct causal links between population dynamics and behavior requires the ability to manipulate mesoscale activity and observe the effect of manipulation across multiple brain regions simultaneously. Here, we develop a novel system for simultaneous cortex-wide optogenetic manipulation, cortex-wide imaging, and brain-wide electrophysiology in awake mice. We designed a genetic strategy to simultaneously express GCaMP8s and the red-shifted opsin ChrimsonR across cortex, achieving spectral separation between imaging and stimulation modalities. We also developed a microscope that combines the light paths of widefield single-photon calcium imaging and galvanometer-targeted laser stimulation, enabling whole-cortex access for both modalities. A long working distance facilitates combination with electrophysiology. The optical preparation remained stable over months, with spatial and temporal resolution suitable for targeting specific cortical regions and time windows in behavioral tasks. Using our approach, we discovered a striking disparity between correlational and causal measures of interaction between cortical regions, at both population and single-neuron resolution. Specifically, we demonstrate that strong unilateral silencing of most cortical regions has minimal detectable effect on ongoing mesoscopic activity and single neuron activity at the matched location in the opposite hemisphere. This technique enables determining the effect of cortical perturbations on cortex-wide activity and on subcortical spiking activity during active behavior, and for designing systems to control activity in closed-loop.

## Introduction

Focal manipulation of one brain region can produce functional effects at distant sites, a phenomenon called “diaschisis” and described over a century ago (von Monakow, 1914). Early studies demonstrated that cortical lesions reduce metabolism in connected subcortical structures and in the contralateral cerebellum (Feeney and Baron, 1986). Functional deficits after a lesion may therefore also reflect disrupted activity in connected, intact regions (Carrera and Tononi, 2014). These observations suggest that causal studies of the neural basis of behavior should be considered in the context of long-range and distributed influences between regions. Recent large-scale recordings have reinforced this view, showing that sensory, motor, and cognitive signals are often represented across cortical and subcortical networks rather than localized to single areas (Makino et al., 2017; Musall et al., 2019; Steinmetz et al., 2019; Stringer et al., 2019; Peters et al., 2021; Zatka-Haas et al., 2021; Ottenheimer et al., 2023; Chen et al., 2024; Manley et al., 2024; International Brain Laboratory et al., 2025a).

Such mesoscale activity patterns, including traveling waves and cortical state fluctuations, are closely related to perception and behavior across species and recording modalities (Fox et al., 2006; Busch et al., 2009; Schölvinck et al., 2015; Engel et al., 2016; Davis et al., 2020; Ye et al., 2026). These distributed activity patterns are consistent with multiple underlying causal structures. Two regions with correlated activity may be functionally interdependent, such that manipulating one changes activity in the other. Alternatively, correlated activity may arise from shared input or parallel processing streams, with no direct influence between the regions. Distinguishing these possibilities requires methods that combine spatially precise, flexibly targeted manipulation with measurement across many regions in the same experiment. Indeed, any manipulation at a single region can produce diverse and far-ranging effects on activity around the brain (Logothetis et al., 2010; Kim et al., 2023). Behavioral outcomes of a manipulation can therefore arise from these downstream effects rather than from the targeted region (Otchy et al., 2015). Determining which changes account for behavioral outcomes requires observing both the local effect of the manipulation and the brain-wide response simultaneously.

Cortex-wide measurement of neural activity is well established. “Widefield” imaging, which uses a low-magnification, large field-of-view microscope and single-photon imaging of intrinsic signals or fluorescent reporters, has been used for decades to measure neural activity across large areas of cortex (Orbach et al., 1985; Grinvald et al., 1986). In recent years, application of this approach to mice expressing genetically encoded fluorescent calcium sensors, also called opto-encephalography (White et al., 2026), has yielded high spatial and temporal resolution and high signal-to-noise ratio of imaging across all dorsal cortical areas (Vanni and Murphy, 2014; Wekselblatt et al., 2016; Couto et al., 2021). Key advantages of the mouse model include thin skulls that permit transcranial imaging and the availability of transgenic lines and viral strategies that enable brain-wide expression of high signal-to-noise calcium sensors. This mesoscale imaging approach has been used to study the relationship of cortical dynamics to perception, action, and cognition (Kyriakatos et al., 2016; Allen et al., 2017; Makino et al., 2017; Musall et al., 2019; Zatka-Haas et al., 2021). In parallel, the same characteristics of mice (transparent skulls and transgenic suitability) have enabled the application of optogenetics across cortical areas (Guo et al., 2014b; Pinto et al., 2019; Zatka-Haas et al., 2021; Kim et al., 2023; Ambrosone et al., 2025; Kochalka et al., 2026). These experiments typically use a similar preparation for transcranial optics, and often express an excitatory opsin in inhibitory neurons to suppress cortical activity around the stimulated region (Atallah et al., 2012; Li et al., 2019), permitting higher precision in space and time than classical pharmacological or lesion approaches for perturbation of brain activity (Martin and Ghez, 1999; Luo et al., 2008; Vaidya et al., 2019). Moreover, it is possible to combine electrophysiology with both widefield imaging (Xiao et al., 2017; Clancy et al., 2019; Peters et al., 2021) and with transcranial optogenetics (Huo et al., 2020; Zatka-Haas et al., 2021). Therefore, we hypothesized that with a suitable genetic strategy and microscope design, it would be possible to combine all three techniques in a single experiment. This approach would enable systematic brain-wide measurement of cortical perturbation effects on mesoscale and single neuron neural dynamics.

Here we introduce a microscope design and genetic strategy for simultaneously measuring and manipulating brain activity across the whole dorsal cortical surface in awake, head-fixed mice using single photon widefield calcium imaging and optogenetics, in combination with subcortical electrophysiology using Neuropixels (Jun et al., 2017; Steinmetz et al., 2021). We use transgenic GCaMP6s (Wekselblatt et al., 2016) or GCaMP8s (Wang et al., 2023) mice retro-orbitally injected with a ChrimsonR virus (Klapoetke et al., 2014) in a PHP-eB serotype vector (Challis et al., 2019). We show that precise, graded measurement and manipulation are simultaneously possible with this strategy, and the measurement and manipulation spectra do not interfere. Additionally, the optical parts of this technique can be used many times within a single subject with repeatable results up to one year after injection. High temporal and spatial precision allows for complex stimulation patterns, including simultaneous multi-target manipulation and generation of traveling waves. Using the optical approach in tandem with electrophysiological recordings, we demonstrate three-modality experiments with whole-brain access. We employed our approach to characterize the responses to optogenetic stimulation across cortex and the underlying single-neuron spiking activity in cortex and subcortical sites. These experiments revealed striking discrepancies between correlational and causal coupling of cortical regions.

## Results

### An optical and genetic strategy for mesoscale measurement and manipulation

We designed a custom microscope that combines widefield calcium imaging (Vanni and Murphy, 2014; Couto et al., 2021) with galvanometer-directed laser stimulation (Lohse et al., 2026) through a shared optical path (Zatka-Haas et al., 2021) (Figure 1A, Table 2). Frames were alternately illuminated with either blue (470 nm, 0.012 mW/mm^2^) or violet (405 nm, 0.019 mW/mm^2^) light, enabling correction for signal changes related to blood flow (Kim et al., 2016; Zatka-Haas et al., 2021). A 638 nm or 594 nm laser was directed by two mirror galvanometers through a scan and tube lens pair. This configuration achieves imaging at a resolution of 17.3 µm/pixel and 70 frames per second (35 frames per second after hemodynamic correction, see Methods) with a field of view of up to 14.2 x 11.8 mm (820 x 685 pixels after 3 x 3 binning, Figure S1A). The laser spot (0.10 mm diameter at half maximum, 0.06-3 mW total power, ∼7-370 mW/mm², Figure S1B) can be directed over a 10 x 12 mm range in the medial-lateral and anterior-posterior axes, respectively (Figure S1C). A working distance of 7.5 cm leaves sufficient space to insert recording electrodes between the objective lens and the skull.

**Figure 1.**
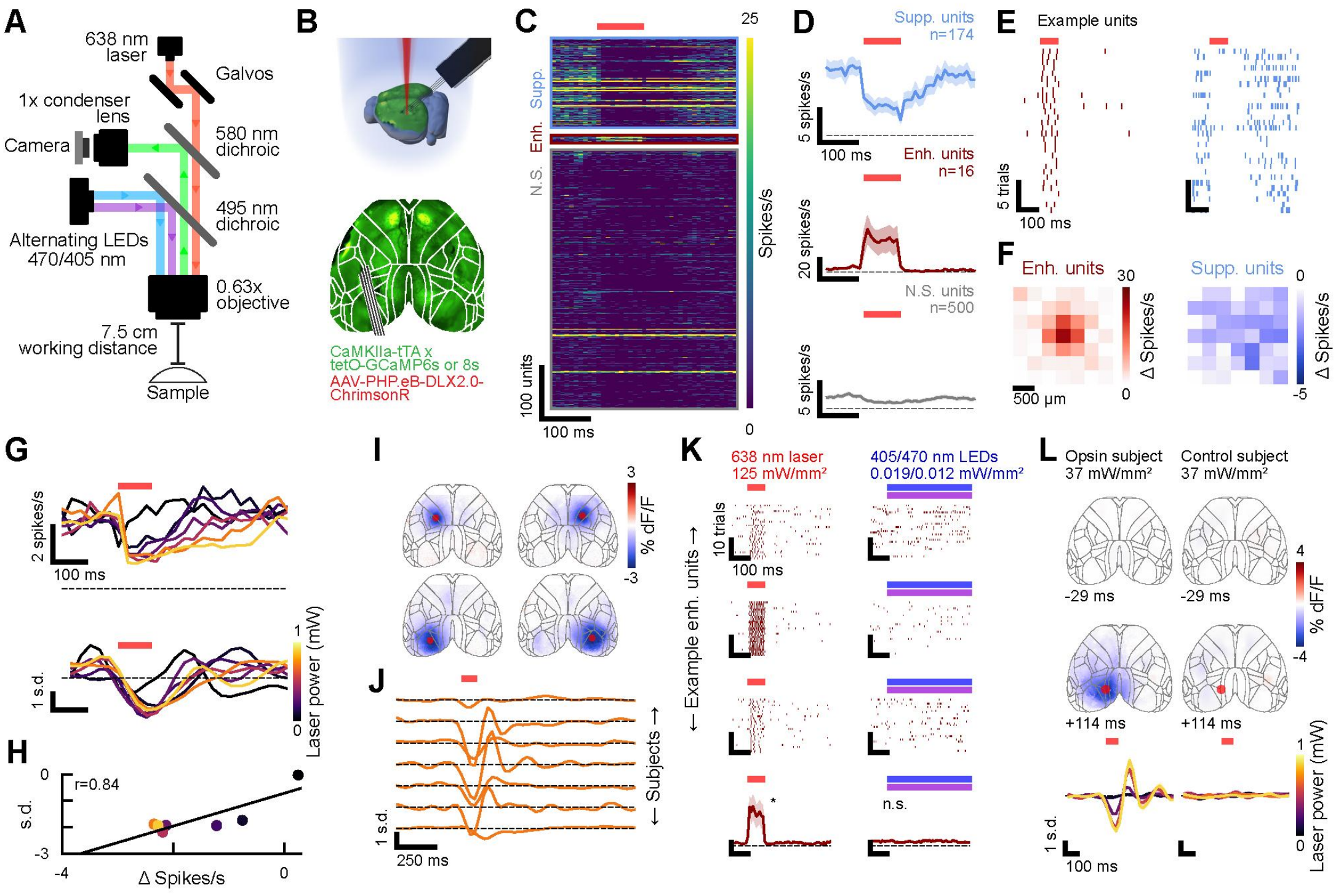
Simultaneous mesoscopic cortical measurement and manipulation via combined widefield imaging, optogenetics, and electrophysiology. **A**. Schematic of the microscope optical path (not to scale). Blue and violet LEDs provide excitation for calcium imaging; emitted fluorescence is directed to the camera. A red laser is steered by galvanometers through the shared path to the brain. **B**. Top, 3D rendering of the preparation, showing LED illumination, the laser, and the probe. Bottom, example mean frame from widefield imaging with 4-shank Neuropixels probe highlighted. **C**. Single-unit firing rate responses to laser stimulation (n=30 trials, example session). Units are categorized by significance and direction of laser response (paired t-test between pre- and post-stimulus spike counts, p<0.05 per unit): enhanced (red), suppressed (blue), and non-significant (gray). **D**. Mean firing rate timecourse for each category in C. Shaded regions indicate s.e.m. across units. Red bar indicates laser stimulus. **E**. Trial-aligned spike rasters for an example enhanced unit (left) and an example suppressed unit (right). **F.** Spatial profile of laser effect on enhanced units (left) and suppressed units (right) across a 7 x 7 grid of laser targets (n=26 trials per target, example session). Color indicates mean change in spike rate. **G.** Timecourse of inactivation measured with electrophysiology (top) and widefield calcium imaging (bottom) at varying laser powers (colored traces). Lines indicate mean; shaded regions indicate s.e.m. across trials (n=30 trials, example session). Red bar indicates laser stimulus. **H.** Magnitude of inactivation measured by widefield imaging (y-axis, standard deviations of deconvolved signal) versus electrophysiology (x-axis, change in spikes per second) across laser powers. Each point represents one power. Pearson’s r=0.84. **I**. Mean dF/F images of calcium response at 114 ms after stimulus onset for different laser target locations. Red circles indicate laser positions. **J.** Deconvolved calcium timecourse in response to 0.43-1.00 mW stimulation across seven subjects (one example session per subject; bottom to top: Subject C1, n=26 trials; Subject C2, n=40 trials; Subject C3, n=50 trials; Subject C4, n=40 trials; Subject C5, n=45 trials; Subject C6, n=30 trials; Subject C7, n=104 trials, 25 ms stimuli). Lines indicate mean; shaded regions indicate s.e.m. across trials. Red bar indicates laser stimulus. Subject C1 (GCaMP6s; bottom row) is not deconvolved. **K**. Top, spike rasters of example enhanced units in response to 638 nm laser (left, n=50 trials) and 405/470 nm imaging LEDs (right, n=130 trials). Bottom, mean peri-stimulus time histogram averaged across all enhanced units (n=7 units, one session). Response to laser: +43.1 spikes/s (evaluated on held-out trials; p<1e-7). Response to LED: -0.6 spikes/s (95% CI [-2.0, +0.8]; Wilcoxon signed-rank test across trials, p=0.26). **L**. Left, mean dF/F images 29 ms before (top) and 114 ms after (middle) laser onset in an opsin-expressing subject (Subject C4, 0.30 mW; n=40 trials), and deconvolved calcium timecourse across laser powers (bottom; lines indicate mean, shaded regions indicate s.e.m. across trials). Right, same as left for a control subject expressing GCaMP only (Subject G2, 0.30 mW; n=40 trials). Red dot indicates the approximate laser target (left V1).

To achieve spectral separation between imaging and stimulation, we paired green-fluorescent GCaMP with the red-shifted channelrhodopsin ChrimsonR (Klapoetke et al., 2014). GCaMP was expressed in excitatory neurons via a CaMKII driver transgenic line (CaMKIIa-tTA, JAX #007004, crossed with tetO-jGCaMP8s, JAX #037717). For cortex-wide opsin expression, we retro-orbitally injected an AAV PHP.eB vector encoding ChrimsonR under the DLX2.0 promoter (Lee et al., 2023), targeting forebrain GABAergic neurons (AAV-PHP.eB-DLX2.0-minBG-ChrimsonR-tdTomato-WPRE3-BGHpA).

### Simultaneous imaging, electrophysiology, and optogenetic stimulation

Electrophysiological recordings confirmed that red-light delivery suppressed most local neurons while enhancing the activity in a small subset. For these validation experiments, we recorded cortical neurons with Neuropixels 2.0 probes (Steinmetz et al., 2021) (n=6 sessions, n=5 subjects, n=3683 total units, 614 ± 97 units per session, mean ± SEM; Figure S2). To minimize light artifacts from both imaging and stimulation light sources, LED and laser onsets and offsets were ramped over short periods (see Methods). On average, 1.8 ± 0.7% (mean ± SEM of n=6 sessions from n=5 subjects) of units showed enhanced firing rates shortly after laser onset, presumably corresponding to opsin-expressing inhibitory neurons (“Enhanced” units; paired t-test, 100 ms pre-onset vs. post-onset window matched to stimulus duration, highest power, n=30-50 trials; Figure 1C-E). Enhanced units had narrower spike waveforms than other units in every session (Figure S2C), consistent with fast-spiking inhibitory interneurons. Nearly all remaining units (86 ± 3%) fired less during the stimulus than at baseline, and their summed firing fell by 59 ± 7% (mean ± SEM across sessions). Individually, 25.7 ± 6.3% of units (“Suppressed” units; mean ± SEM across sessions) were significantly suppressed almost immediately after laser onset. Suppression recovery slowed with power (Figure 1G; Figure S2B), from within 60 ms of laser offset at the lowest powers (0.08 to 0.2 mW) to 320 ms at 0.88 mW. Among significantly suppressed units, firing fell by a median of 88% (IQR 79-100%), and 28% were silenced completely during the stimulus. Units in all three response categories were present across cortical depths (Figure S2D). Direct ChrimsonR activation was spatially restricted, with enhanced units driven by laser targets spanning 601 μm around the recording site (half-maximum diameter; 95% CI: 366-765 μm; n=6 units; Figure 1F, left). At 1 and 3 mW, suppression remained detectable 2 mm from the laser target (Figure S2E).

Widefield imaging reliably detected laser-evoked suppression of activity across cortical regions and subjects. Consistent with the rapid suppression measured in electrophysiology, the widefield response was detectable 23 ms after laser onset (median; IQR 15-31 ms; n=18 sessions) and reached half the mean response at 44 ms (Figure S3). We deconvolved the widefield signal to estimate population spiking, using a kernel fitted to sessions with simultaneous imaging and electrophysiology (n=7 sessions, 4 subjects; Figure S4). The magnitude of inhibition scaled with laser power and was strongly correlated between electrophysiology and widefield imaging (Figure 1H, Pearson’s r=0.84). Inhibitory responses were consistent across multiple target laser locations on the dorsal cortical surface (Figure 1I). Reliable simultaneous calcium imaging and optogenetic manipulation was achieved in all seven opsin-expressing mice (Figure 1J, Table 1). Enhanced activity was not observed in widefield imaging, as GCaMP expression in this preparation is restricted to excitatory neurons.

The widefield imaging and optogenetic manipulation light channels were spectrally separate. A potential concern with our strategy is that red-shifted opsins have weak short-wavelength sensitivity (Klapoetke et al., 2014), but this did not create a confound in practice. We found no response from enhanced units when blue and violet imaging LEDs were present without laser stimulation (Figure 1K; -0.6 spikes/s, 95% CI [-2.0, +0.8], n=130 trials). This is likely due to the low light levels needed to obtain high signal-to-noise ratios in widefield imaging (0.012 mW/mm^2^ for blue; 0.019 mW/mm^2^ for violet, compared to 8.7 mW/mm^2^ for laser stimulation at the lowest power that produced a detectable response in the most sensitive subject, see Methods). A 580 nm longpass dichroic and 530/55 nm emission filter placed before the imaging camera prevented red light from contaminating the imaging channel directly. In control subjects without the ChrimsonR opsin, laser stimulation produced no excitatory or inhibitory effects (Figure 1L, right). However, at high laser powers, anterior laser stimulation elicited off-target visual responses (Figure S5), presumably via retinal photoreceptor activation (Danskin et al., 2015; Nikbakht and Diamond, 2021). Prior work has shown that this effect might be reduced with retinal adaptation or shorter-wavelength laser stimulation (Danskin et al., 2015; Weiler et al., 2024).

### Long-term, high-resolution optogenetic manipulation with flexible spatial control

Laser-evoked inactivation did not decline over time in the three subjects we tested repeatedly (Figure 2A, B; n=28 sessions spanning 11 to 53 weeks after injection). In the first subject (C1, not shown), which received a higher viral dose (Table 1), the opsin could no longer be driven 52 weeks after injection. We did not measure this quantitatively. Later subjects received a lower dose and were tested repeatedly over weeks.

**Figure 2.**
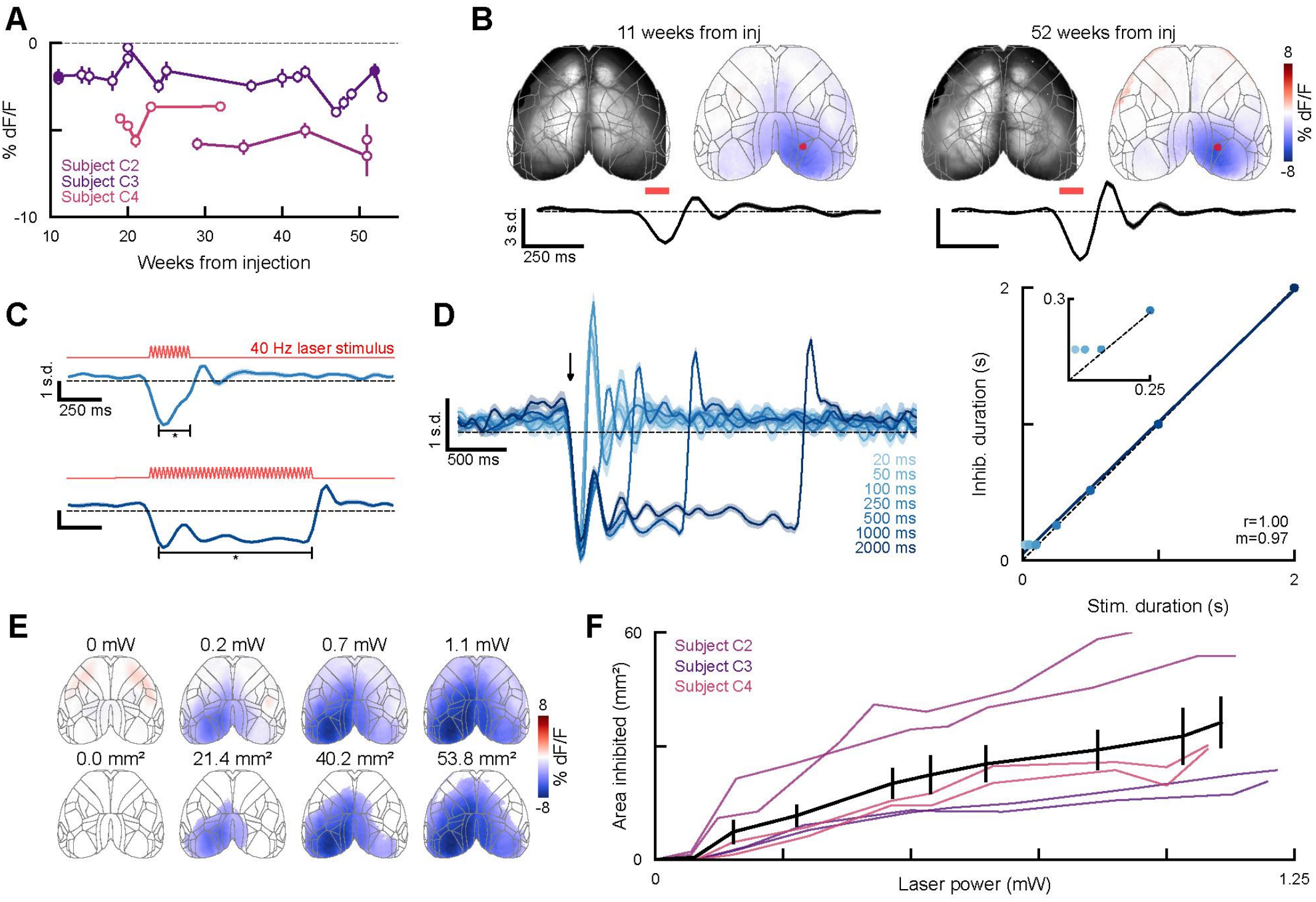
Temporal and spatial resolution of optogenetic manipulation. **A.** Evoked response amplitude against time from viral injection, for three subjects with repeated measurements (C3, 0.18 mW, n=18 sessions; C2, 0.50 mW, n=5 sessions; C4, 0.50 mW, n=5 sessions). Markers and error bars indicate mean ± SEM across trials at the most-suppressed pixel (chosen on held-out trials). Filled markers indicate sessions plotted in B. **B.** Field of view (left) and laser response maps 114 ms after laser onset (right) from two sessions 41 weeks apart (Subject C3, 0.5 mW). Red dot indicates laser position. Bottom, deconvolved calcium response at the most-suppressed pixel, mean ± SEM, n=50 trials per session. Red bar indicates laser stimulus. **C.** Deconvolved calcium responses to 250 ms and 1000 ms stimuli in one session (Subject C4, 0.5 mW; solid line, mean; shaded region, SEM; n=35 trials). Red line indicates laser stimulus shape and duration. Bracket indicates the interval of significant suppression (see Methods). **D.** Left, deconvolved calcium responses for all stimulus duration conditions (n=35 trials each). Right, inactivation duration (computed as in C) as a function of stimulus duration. **E.** Mean dF/F maps after laser onset at four laser powers (0, 0.2, 0.7 and 1.1 mW) in one session (Subject C2, n=40 trials per condition). Top, full map; bottom, restricted to where suppression exceeds 2% dF/F, with the suppressed area (mm²) indicated above each map. **F.** Area of suppression exceeding 2% dF/F as a function of laser power. Thin lines, individual sessions (n=40 trials per power); thick line, mean ± SEM, n=6 sessions from n=3 subjects.

The laser stimulus can be controlled to produce different temporal and spatial patterns of inactivation. We reliably controlled the duration of cortical inactivation using a 40 Hz sinusoidal stimulus (Figure 2C, D). The sinusoidal light waveform reduced adaptation of photosensitive ion channels relative to constant-amplitude stimulation (Li et al., 2019), producing stable steady-state inactivation over seconds (Figure 2D). Inactivation duration scaled with stimulus duration (Figure 2D). We also observed that higher laser powers produced a larger area of significant inactivation (Figure 2E, F; median within-session Spearman ρ=0.97, n=6 sessions; p ≤ 1e-4, permutation test). This effect is likely mediated by stronger synaptic effects at higher laser powers (rather than increased laser scattering, see Figure 1F).

The scanning galvanometers and laser power were controllable with sufficient speed and precision to design a wide range of custom stimuli. We inactivated two target areas simultaneously by rapidly scanning the galvos between targets, pausing at each target (Figure 3A). The laser was activated during each pause and turned off during galvo scanning. Using this approach, we simultaneously inhibited left and right primary somatosensory cortices. Single-target stimulation suppressed activity around the stimulated site, without the contralateral peak seen with two targets (Figure 3B). We also designed stimuli to elicit complex spatiotemporal patterns, such as traveling rotating waves (Ye et al., 2026), by scanning the laser in a circular pattern (Figure 3C). Rotating waves were generated with direction and center positions matching the designed laser stimulus (Figure 3D).

**Figure 3.**
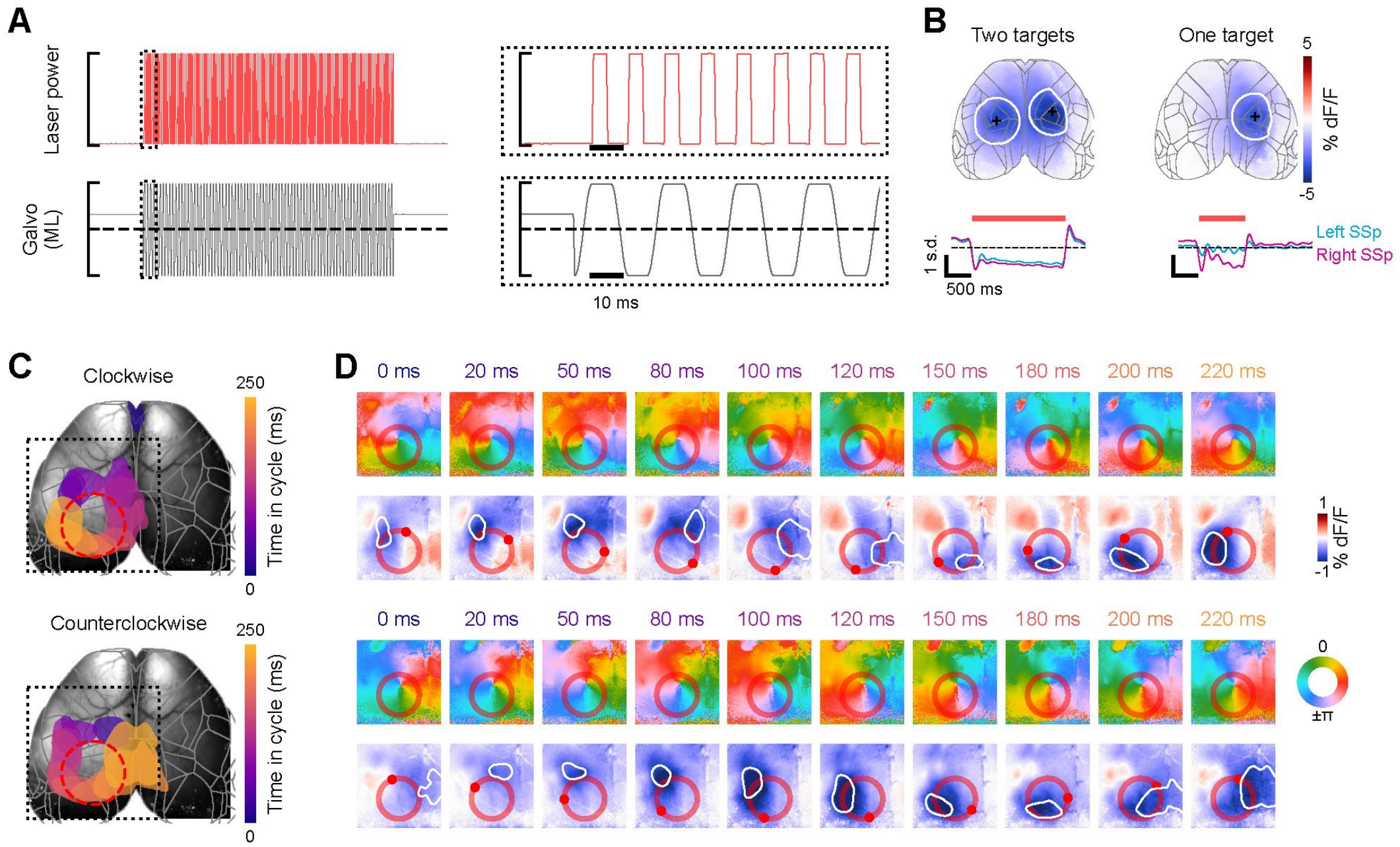
Flexible spatiotemporal control of neural activity. **A.** Schematic of hardware control for simultaneous multi-target optogenetic manipulation. Top, laser stimuli are delivered for 5 ms while the galvos are paused at each target. Bottom, galvos move rapidly between two target spots. **B.** Top left, calcium activity response to multi-target inhibition (Subject C6, n=600 trials). Top right, calcium activity response to single-target inhibition in the same subject (n=500 trials). Crosses mark suppression peaks; contours indicate the region where suppression exceeds 50% of peak. Bottom, timecourses of deconvolved calcium responses in left and right SSp during multi-target (left) and single-target (right) inhibition. **C.** Rotating wave generation via optogenetic inhibition. Red dashed circles indicate laser path; black dotted box indicates ROIs plotted in D. In each phase, contours outline the region around the strongest suppression (above 70% of maximum), colored by time during the laser rotation cycle (Subject C7; n=4 cycles per trial, n=30 trials). **D.** Top, example frames from calcium imaging and phase maps during clockwise rotating wave generation. Bottom, as top but for counterclockwise stimuli. Circles indicate laser path, dots indicate laser position during frame. Contours as in C. Frames are averaged across cycles.

### Cortex-wide stimulation modulates single neurons in cortex and subcortical structures

Cortical optogenetic manipulation also affected subcortical areas beyond the reach of widefield imaging. We recorded single units with Neuropixels 2.0 probes during simultaneous widefield imaging and photostimulation (Figure 4A; n=2641 units passing quality control from n=15 sessions in n=6 subjects). Cortical sessions yielded 145 ± 91 units (median ± median absolute deviation; n=10 sessions; Figure 4B), and subcortical sessions yielded 53 ± 9 units (n=4 thalamic and n=1 striatal sessions). We simultaneously observed widefield and population spiking responses to optogenetic stimulation in cortical and subcortical recordings (Figure 4C). Photostimulation suppressed some units, enhanced others, and left others unchanged (Figure 4D).

**Figure 4.**
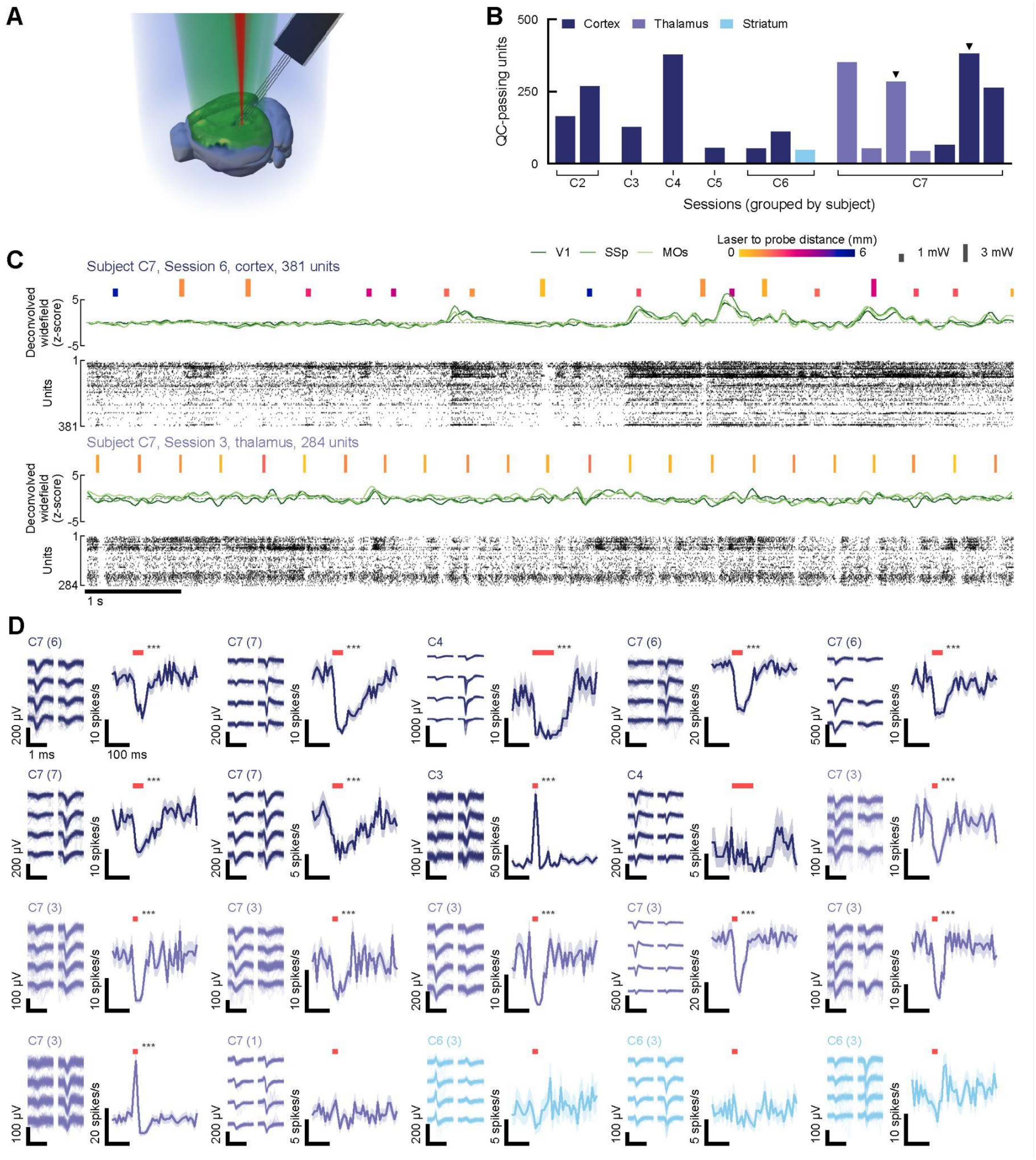
Cortical stimulation modulates single neurons in cortex and subcortical structures. **A.** Schematic of experimental setup. **B.** Number of units passing quality control in each session (n=15 sessions from n=6 subjects). Colors indicate recorded areas; triangles indicate example sessions in C. **C.** Example timeseries from a cortical (top) and a thalamic (bottom) electrophysiology session. Bars indicate laser stimuli; traces show deconvolved widefield activity in V1, SSp, and MOs. Rasters show spikes of all units passing quality control. **D.** Example single units from cortex, thalamus, and striatum. Labels indicate subject and session; colors indicate recorded areas, as in B. Left, raw spike waveforms (n=100) on nearby channels. Right, firing rate at the most responsive laser targets (mean ± SEM across trials). Red bar indicates laser stimulus. Asterisks indicate p < 0.05 (*), p < 0.01 (**), and p < 0.001 (***) (paired t-test).

### Correlational and causal coupling at single-cell and population scales

Optogenetic mapping revealed cortical coupling structure not identifiable from imaging alone. Homotopic cortical areas (i.e. at the same location on opposite hemispheres) exhibited strongly correlated spontaneous activity (median r = 0.88, n=101 sessions; Figure 5A) (Shimaoka et al., 2019). These bilateral correlations could reflect the influence of direct cross-hemispheric projections (Oh et al., 2014) or of shared upstream inputs (Tyszka et al., 2011). To test this, we probed causal coupling with cortex-wide optogenetic manipulation, and found that perturbations were not reflected bilaterally except near the midline (Figure 5B). Thus, while correlational coupling between hemispheres was strong (Figure 5C, left), causal coupling was predominantly local (Figure 5C, right). We quantified this by fitting a linear regression model to predict activity in a target region from spontaneous contralateral activity. The model performed well on held-out spontaneous data (median R² = 0.78) but failed to predict optogenetically driven changes at most locations (median R² = -0.11; at least 2 mm from the midline, -0.43 against 0.67 for spontaneous activity, below zero for 90% of targets; n=8 sessions; Figure 5D-E). In other words, although spontaneous activity was highly correlated across hemispheres, evoked changes at one location poorly predicted evoked changes at its homotopic location (Figure 5D-E).

**Figure 5.**
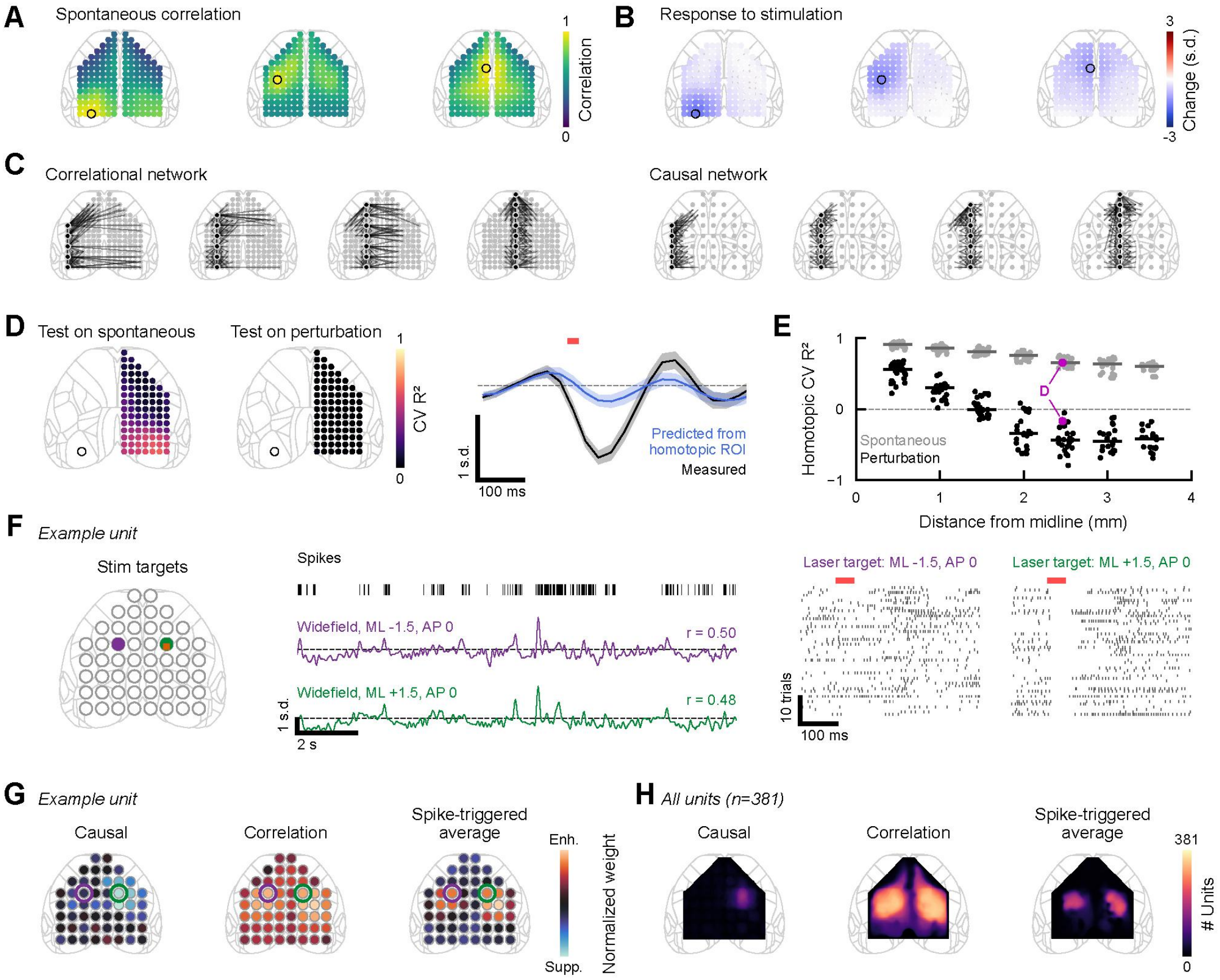
Correlational and causal connectivity diverge at population and single-neuron scales. **A.** Spontaneous correlation between an example target area (black circle) and cortex-wide ROIs for three example targets (mean across n=101 sessions in 25 subjects). Lines indicate each target’s correlational network edges (as in C). **B.** Mean response to stimulation (s.d. of deconvolved calcium activity; n=8 sessions) at the three targets in A. Lines indicate each target’s causal network edges (as in C). **C.** Correlational (left) and causal (right) networks plotted with each target’s 20 strongest edges. **D.** Cross-validated R² for an example target area (black circle) predicted from each contralateral ROI, with models trained on spontaneous activity and tested on held-out spontaneous activity (left) or on stimulation-evoked changes 0 to 57 ms after laser onset (middle). Right, evoked change at the stimulated target (ML -2.5 mm, AP -3 mm; black) and its prediction from the homotopic location (blue), mean ± SEM across sessions (n=8 sessions from n=2 subjects). Red bar indicates the laser stimulus. **E.** Cross-validated R² for each ROI predicted from its homotopic ROI, for spontaneous activity (gray) and evoked changes (black), against distance from the midline (median across n=8 sessions). Bars indicate the median at each distance; magenta indicates the example in D. **F.** Example unit. Left, stimulation targets, with two example targets highlighted (purple, ML -1.5 mm; green, ML +1.5 mm; AP 0 mm). Orange square indicates recording site. Middle, spike times with simultaneous widefield activity at example targets; *r* indicates Pearson correlation between binned spiking and widefield activity. Right, spike rasters aligned to laser onset at each of the two targets (n=50 trials per target). Red bars indicate the laser stimulus. **G.** Causal, correlation, and spike-triggered average maps for the unit in F at each of the 52 targets. Each map is normalized to its maximum absolute value. Circled positions indicate the two targets in F. **H.** Number of units whose causal (left), correlation (middle), and spike-triggered average (right) map exceeded 70% of its peak at each location, within the stimulated grid (n=381 units passing quality control; one session, one subject).

Correlational and causal coupling also differed in spatial extent for individual cortical units. Spiking was correlated with widefield activity at many locations, but only altered by stimulation at a subset of locations (Figure 5F). We compared three measures of spatial coupling between single units and global cortical activity. The causal map captured the magnitude of response to laser stimulation integrated across the response time course. The correlation map was the Pearson correlation between binned spiking and the calcium activity at each location. The spike-triggered activity map was the partial correlation between binned spiking and the calcium activity at each location, controlling for the shared cortex-wide signal (Clancy et al., 2019). For the example unit, correlation and spike-triggered maps were high across most of the target grid, while the causal map was confined to a small number of adjacent targets (Figure 5G). Although nearly all units had bilateral correlation and spike-triggered maps (Figure 5H), only 50 of 381 had a detectable causal footprint. These causal footprints were restricted to the hemisphere of the recording site and lay close to it (median 0.44 mm, against 1.27 mm for correlation maps). Correlational coupling therefore reflected a unit’s participation in distributed cortical activity rather than the sources of causal influence on its firing.

## Discussion

Here we developed a system for simultaneous mesoscopic measurement and manipulation of mouse cortical activity in combination with large-scale electrophysiology. We observed reliable inactivation of neural populations across the dorsal cortical surface in awake mice, measuring these effects with both widefield calcium imaging and electrophysiological recordings. The spectra of the two optical modalities were effectively separable: the blue and violet lights used for fluorescence imaging did not activate the opsin, and the red light used to drive the opsin did not interfere with the green imaging channel. The inactivation magnitude depended on both laser intensity and laser stimulus duration; higher laser intensities caused larger spatial inactivation across the cortex. The viral strategy remained stable for up to one year after injection, and though the magnitude of inactivation by laser power varied across subjects, the relationship between laser power and inactivation magnitude was approximately linear in each. We measured causal cortico-subcortical interactions at single-neuron resolution, establishing a method to trace causal influences from cortex throughout the brain alongside monitoring of cortex-wide responses to the same perturbations. Finally, we compared correlational coupling, estimated from spontaneous calcium activity, with causal coupling, estimated from responses to optogenetic perturbation, and found that the two diverged substantially at both mesoscopic and single neuron scales. At the population scale, homotopic cortical areas were strongly correlated during spontaneous activity, yet perturbations were largely confined ipsilaterally.

We designed the optical system to be cost-effective, to rely on widely available genetic tools, and to be compatible with high-density electrophysiology. For imaging, a red-shifted calcium sensor (Dana et al., 2016) could in principle be used instead of GCaMP, paired with a blue-shifted opsin (Boyden et al., 2005; Klapoetke et al., 2014). However, red-shifted calcium indicators have substantially lower signal-to-noise ratio than GCaMP (Dana et al., 2016), and fewer transgenic lines are available. Since our system did not have measurable cross-talk between the imaging and optogenetic spectra, our choice is advantageous. This system is also constrained to head-fixed mice, rather than freely moving and naturally behaving subjects. Though head-mounted widefield imaging microscopes have been developed (Scott et al., 2018; Rynes et al., 2021), targetable stimulation requires additional modifications of those systems (White et al., 2026). Furthermore, combining electrophysiological measurements, as we have demonstrated here, would be a significant additional challenge. The present system is compatible with the large range of behaviors that have been developed for head-fixed mice (Carandini and Churchland, 2013; Guo et al., 2014a; Koh et al., 2025; Doncheck et al., 2026).

The spatial spread of inactivation that we observed was unexpectedly large, with suppression detectable several millimeters from the laser target (Figure 2E, F), despite the small size of the focused laser beam (0.10 mm diameter at half maximum, Figure S1B). We considered that light scattering might compromise spatial precision; however, our electrophysiological observations suggest this is not the case: neurons activated by the laser (i.e. ChrimsonR-expressing inhibitory interneurons, which do not express GCaMP) were mostly activated near the laser location (Figure 1F), though laser stimulation further away did suppress many of the other recorded neurons (presumably including excitatory neurons expressing GCaMP under the CaMKII driver; Figure 1F). The local effect of the laser on inhibitory interneurons but longer-range suppression of excitatory neurons, as reported previously with similar optogenetic strategies (Li et al., 2019), suggests that the range of suppression is determined by network propagation of the suppressive effect. In the future, our method could be used to carefully map the zone of influence of each cortical location, i.e. the specific set of areas affected by its inactivation, which we do not expect to be symmetrical. Thus, our method is suitable for studying network-level effects elicited by bulk stimulation, in contrast to two-photon targeted stimulation approaches that measure the effects of individual neurons or small populations (Packer et al., 2015; Chettih and Harvey, 2019; Gill et al., 2020).

Correlational and causal coupling between cortical regions diverged at both single-unit and population scales. For single units, correlational and spike-triggered maps were spatially broad and typically bilateral, while responses to perturbation were confined to nearby targets (Figure 5G). At the population scale, homotopic areas were among the most strongly correlated pairs in cortex, yet suppression of one area produced little change in its homotopic partner, despite direct callosal projections (Oh et al., 2014). Our results suggest that networks defined from correlated activity differ from maps of causal influence. Such correlation-based networks have been widely used to describe cortical organization (Vincent et al., 2007; Smith et al., 2009; Vanni and Murphy, 2014; Clancy et al., 2019). Homotopic correlation is among the strongest and most reproducible features of resting-state functional connectivity across species and modalities (Fox and Raichle, 2007; Vincent et al., 2007; Mohajerani et al., 2010; Shimaoka et al., 2019; Kim et al., 2023; Ye et al., 2026), and has been attributed in part to callosal connections (Mohajerani et al., 2010; Shimaoka et al., 2019). While prior work has demonstrated a dissociation between causal and correlational interactions with hemodynamic measurements (Bauer et al., 2018; Kim et al., 2023), here we demonstrate the same divergence in spiking and calcium activity, establishing that the dissociation does not arise only from aspects of blood flow that are decoupled from underlying neural activity. Our results suggest that interhemispheric drive is insufficient to produce correlation of this magnitude. Bilaterally coordinated thalamic drive or neuromodulatory systems with bilateral cortical projections may produce these correlations. The disconnect between causal and correlational network interactions calls into question the causal relevance of coordinated networks such as the default mode network (Raichle et al., 2001), the dorsal and ventral attention networks (Corbetta and Shulman, 2002), the frontoparietal control network, and others (Uddin et al., 2019). The need for causal methods to probe such distributed networks is well-recognized (Fox, 2018; Reid et al., 2019; Siddiqi et al., 2022), and our results serve to both highlight the urgency of approaches for this in humans, and provide a specific method to achieve causal dissection of cortical networks and their impact across the brain in a preclinical model.

Finally, our method will facilitate studies of cell type function in distributed neural circuits, as any combination of promoters may be used to drive the GCaMP sensor and opsin expression. The advent of enhancer virus promoters, such as Dlx2.0 employed here, has substantially extended the range of cell types that can be targeted with the same systemic viral injection approach we used (Ben-Simon et al., 2025). In combination with electrophysiology in subcortical targets, our approach promises to enable multi-scale investigations of the causal structure of interactions between cortical and subcortical areas with single neuron resolution and cell-type specificity. These may ultimately resolve the causal relevance of mesoscale cortical state dynamics, oscillations, and traveling waves on perception and behavior.

## Declaration of generative AI

During the preparation of this work, the authors used Claude (Anthropic) to test and validate analysis code, proofread text, and verify background literature. The authors reviewed and edited the content as needed and take full responsibility for the content of this manuscript.

## Resource Availability

A complete, downloadable parts list and an interactive 3D model of the rig are available at widefieldopto.annajxli.com. A representative subset of the data is also available; the full dataset will be deposited in a public repository upon publication.

## Acknowledgements

We thank Marius Pachitariu for contributing the tetO-jGCaMP8s mouse line. We thank Michael Krumin for consultation on microscope design. We thank Tanya Daigle for consultation on the genetic strategy. We thank Ljuvica Kolich and Kimberly Miller for assistance with mouse husbandry and breeding. We thank the Allen Institute for Brain Science Viral Technology team for viral packaging and titer determination. This work was supported by the NIH National Eye Institute (T32EY07031 to AJL, 1F31EY035880 to AJL), the Simons Foundation Shenoy Undergraduate Research Fellowship (PM), the Pew Biomedical Scholars Program (NAS), the Klingenstein-Simons Fellowship in Neuroscience (NAS), the National Science Foundation (award 2142911 to NAS and award 2024364 to NAS), and the NIH BRAIN Initiative (UG3MH120095 to JTT).

## Author contributions

NAS designed and built the microscope. NAS designed the genetic strategy in consultation with JTT. XO-A cloned the construct for the opsin virus. ZY performed retroorbital virus injections. AJL, ZY, and AJB performed surgeries. PM and AJL collected the data, with additional contributions by AEL, ZY, and AJB. PM and AJL performed data analysis and visualization. PM, AJL, and NAS wrote the first draft of the manuscript, and all authors reviewed and edited. NAS supervised and obtained primary funding for the project.

## Methods

### Animals

All experimental protocols were conducted according to US National Institutes of Health guidelines for animal research and approved by the Institutional Animal Care and Use Committee at the University of Washington.

#### Mouse Lines

We used double-transgenic mice obtained by crossing CaMKII-tTA (B6.Cg-Tg(Camk2a-tTA)1Mmay/DboJ; Jax #007004) with either tetO-GCaMP6s (B6;DBA-Tg(tetO-GCaMP6s)2Niell/J; Jax #024742) or tetO-jGCaMP8s mice (B6;D2-Tg(tetO-GCaMP8s)1Genie/J; Jax #037717, provided by M. Pachitariu; (Wang et al., 2023)). To express the opsin, we retro-orbitally injected mice aged P28-42 with the DLX2.0-ChrimsonR-tdTomato opsin packaged in a PHP.eB serotype AAV. The ChrimsonR particles were produced from pAAV-Syn-ChrimsonR-tdT (Addgene #59171).

In total, we used twelve mice (ten female, two male) for experiments (73 sessions, plus two sessions used only to fit the deconvolution kernel; Table 1). All twelve expressed a transgenic calcium indicator (eleven GCaMP8s and one GCaMP6s). Seven of the twelve expressed ChrimsonR under the DLX2.0 promoter (65 sessions).

The remaining five expressed no opsin (8 sessions). Eight mice contributed sessions with simultaneous widefield imaging, optogenetic activation, and electrophysiological recordings: six of the seven DLX2.0-ChrimsonR mice (18 sessions) and two opsin-free mice (one session each). For Figure 5A and C, we also used 101 sessions of spontaneous imaging from 25 CaMKII-tTA;tetO-GCaMP8s subjects of both sexes.

**Table 1.**

| **Mouse ID** | **Sex** | **Genotype** | **Injected virus** | **Water restricted for sessions** | **Total sessions (with ephys)** | **Figure panels** |
|---|---|---|---|---|---|---|
| ZYE_0069 | F | tetO-GCaMP6s | AAV-PHP.eB-DLX2.0-ChrimsonR-tdTomato, 2.7e12 GC in 150 uL | No | 1 (0) | 1J |
| "Subject C1" |  |  | PBS |  |  |  |
| AB_0032<br>"Subject C2" | F | tetO-GCaMP8s | AAV-PHP.eB-DLX2.0-ChrimsonR-tdTomato, 1.6e12 GC in 100 uL PBS | No | 5 (2) | 1C-E, 1G-H, 1J, 2A, 2E-F, 4B, 5A, C |
| AL_0033<br>"Subject C3" | M | tetO-GCaMP8s | AAV-PHP.eB-DLX2.0-ChrimsonR-tdTomato, 1.6e12 GC in 100 uL PBS | Yes | 28 (2) | 1I-K, 2A-B, 2F, 4B, 4D, 5A-E |
| AL_0034<br>"Subject C4" | F | tetO-GCaMP8s | AAV-PHP.eB-DLX2.0-ChrimsonR-tdTomato, 1.6e12 GC in 100 uL PBS | Yes | 6 (1) | 1J, 1L, 2A, 2C-D, 2F, 4B, 4D |
| AL_0036<br>"Subject C5" | F | tetO-GCaMP8s | AAV-PHP.eB-DLX2.0-ChrimsonR-tdTomato, 1.6e12 GC in 100 uL PBS | Yes | 3 (2) | 1F, 1J, 4B |
| AL_0039<br>"Subject C6" | F | tetO-GCaMP8s | AAV-PHP.eB-DLX2.0-ChrimsonR-tdTomato, 1.6e12 GC in 100 uL PBS | Yes | 11 (4) | 1J, 3A-B, 4B, 4D, 5A-E |
| AL_0041<br>"Subject C7" | F | tetO-GCaMP8s | AAV-PHP.eB-DLX2.0-ChrimsonR-tdTomato, 1.6e12 GC in 100 uL PBS | No | 11 (7) | 1J, 3C-D, 4B-D, 5F-H |
| AL_0023<br>"Subject G1" | M | tetO-GCaMP8s | none | Yes | 2 (1) | 5A, C |
| AL_0035<br>"Subject G2" | F | tetO-GCaMP8s | none | Yes | 2 (0) | 1L, 5A, C |
| ZYE_0087<br>"Subject G3" | F | tetO-GCaMP8s | none | Yes | 1 (0) | 5A, C |
| ZYE_0088<br>"Subject G4" | F | tetO-GCaMP8s | none | No | 1 (0) | 5A, C |
| AL_0046<br>"Subject G5" | F | tetO-GCaMP8s | none | Yes | 2 (1) | 5A, C |

### Surgery

For opsin expression, we retro-orbitally injected 4-6 week old mice with the AAV-PHP.eB-DLX2.0-ChrimsonR virus (typically 1.6e12 GC diluted in 100 uL PBS, see Table 1). Animals were anesthetized with isoflurane (4% in O2) and injected with virus diluted into 100-150 uL of PBS. After mice reached P48 or later, an implant surgery was performed under isoflurane (1-4% in O2). Briefly, animals were given carprofen (5 mg/kg) subcutaneously in the shoulders and lidocaine (2 mg/kg) subcutaneously in the surgical area above the skull. The skin was cleared to reveal the surface of the dorsal skull. The edges of the incision were glued to the skull with cyanoacrylate (VetBond, World Precision Instruments) to protect the underlying muscle. The skull was treated with 10% citric acid (Dentin Activator Liquid, Parkell) to improve the bond between skull and implant.

Then, a 3D-printed recording chamber was secured to the skull with dental cement (Metabond, Parkell). Thin layers of UV-cured optical glue (Norland Optical Adhesive 81, Norland Products) were applied to the exposed surface of the skull inside the chamber. A 3D-printed titanium headpost (ProtoLabs) was then cemented to the posterior end of the recording chamber. After surgery, mice were treated with carprofen for two days and given at least one week to recover before experiments.

### Microscope design

We designed the microscope to have a single shared light path to the brain, with a triple-dichroic setup. The GCaMP excitation light path involved blue (470 nm) and violet (405 nm) LEDs combined with a 425 nm dichroic mirror and coupled into a liquid-core light guide (Cairn OptoLED system). The blue/violet excitation light was introduced to the central light path at a right angle and reflected off a 495 nm dichroic mirror downward towards the 0.63x objective lens and brain. The green GCaMP emission light passed through the 495 nm dichroic mirror and reflected off a 580 nm dichroic mirror to exit the central light path at a right angle towards the 1x condenser lens and camera. The red light for optogenetic excitation was produced by a 638 nm diode laser coupled to a Ø50 μm, 0.22 NA fiber patch cable. In some experiments, a 594 nm diode laser coupled to a Ø105 μm, 0.22 NA fiber patch cable was used instead (see Table 2). The fiber output was collimated and coupled into a two-dimensional galvanometer mirror system to steer the beam downwards from the top of the central light path. This light passed through scan and tube lenses with long focal lengths such that the red light could travel through the long central chamber housing the 580 and 495 nm dichroics before being focused on the brain by the objective lens. See Table 2 for a complete parts list.

An alternative strategy to introduce the red laser light could have been by a separate light path with a separate objective lens, for example angled toward the brain from above and to the side of the subject. This system would have been simpler in the sense of avoiding the need to develop a way to couple the red light into the same light path as the imaging. However, our approach has several advantages: 1) There are no extra parts around the microscope relative to a standalone widefield microscope, preserving as much space as possible for combining the imaging and stimulation with electrophysiology; 2) The laser light naturally has access to the same field of view as the microscope and does not require a perspective transformation to map galvanometer voltages to coordinates on the surface of the brain. 3) The surface of the brain is as close to the focal plane of the laser as possible - if the light were introduced at a tilt from the side, the laser would be differently in focus at different points on the skull.

For beam steering, digital micromirror devices (DMDs) are an alternative approach to the galvo-targeted stimulation used here (Kim et al., 2023; Kochalka et al., 2026). Whereas DMD-based patterning requires a multi-watt source to compensate for distributing light across the full micromirror array, galvanometer steering concentrates the beam into a single focal spot, allowing a significantly lower-power laser to achieve equivalent intensities.

**Table 2.**

| **Item** | **Manufacturer** | **Part number** |
|---|---|---|
| 60 mm cage system for optics | Thorlabs | ER series rods, LCP09 cage plates |
| Laser (638 nm) | Omicron Laserage | LuxX 638nm-200mW |
| Laser (594 nm) | Cobolt | 06-DPL, 100 mW |
| Laser fiber (638 nm) | Thorlabs | M42L01 |
| Laser fiber (594 nm) | Thorlabs | M43L01 |
| Collimating lens | Thorlabs | F280FC-A |
| Galvos | Thorlabs | GVS002 |
| Galvo/laser mount | Thorlabs | GCM102/M |
| Laser to mount coupler | Thorlabs | AD11F |
| Lens tube | Thorlabs | SM2V15 |
| Scan lens, f=100 mm | Edmund Optics | 45-353 |
| ND filter | Thorlabs | NE2R09A |
| Tube lens, f=300 mm | Thorlabs | AC508-300-AB |
| Camera | Basler | acA2440-75m |
| **Blue/violet imaging LEDs** |  |  |
| OptoLED power supply | Cairn | P1110/002/000 |
| Violet OptoLED head | Cairn | P1105/405/LED |
| Blue OptoLED head | Cairn | P1105/470/LED |
| Dual port microscope coupling | Cairn | P1210/CON/002 |
| Filter cube for emission filters | Cairn | P290/000/200 |
| Longpass dichroic beamsplitter (425 nm; emission filter and combiner for blue LED) | Chroma | T425lpxr-UF2 |
| Bandpass filter (395-415 nm; emission filter for violet LED) | Chroma | ET405/20x |
| UV-transmitting liquid light guide, 3 mm core diameter | Cairn | P135/015/003 |
| LED head to fiber optic coupler | Cairn | P1121/000/000 |
| **THT Macroscope (SciMedia)** |  |  |
| Epifluorescence box with 495 nm dichroic mirror | BrainVision | THT-FLSP |
| Epifluorescence box with 580 nm dichroic mirror and 530/55 nm emission filter | BrainVision | THT-FLSP |
| Condensing lens coupler for camera | BrainVision | CDAD-1 |
| Condensing lens | Leica | PlanApo 1x M-series |
| Objective | Leica | PlanApo 0.63x M-series |

### Widefield calcium imaging and optogenetic experiments

For microscope part numbers and optics details, see Table 2. Images were captured at 70 Hz and 560 x 560 pixel frame size (after 3×3 binning). The microscope uses a 0.63x objective lens with a 1x condenser lens at the camera; the resulting field of view is 9.7 x 9.7 mm. For imaging the calcium indicator, frames were alternately illuminated with blue (470 nm) and violet (405 nm) light for hemodynamic correction (see Widefield data post-processing). In order to minimize light artifacts from LED illumination during electrophysiology, the onset and offset of all LED pulses were ramped over 4 ms in a sinusoidal shape. For optogenetic activation, a 638 nm laser was fixed above the microscope scan and tube lenses. The position of the laser was controlled by two mirror galvanometers. During experiments, mice were headfixed under the objective and behind three 60 Hz refresh rate screens (Adafruit LG LP097QX1). A 3D printed plastic cone glued to light-blocking fabric (Thorlabs BK5) was fixed to the implant well and screens to prevent light contamination. The mouse forepaws could turn a rotating rubber wheel with a rotary encoder. A camera (FLIR Chameleon3) with IR filter and 16 mm focal length lens (Thorlabs MVL16M23) captured face and paw movements.

At least two days before experiments, mice were acclimated to handling and head fixation. In order to maintain an awake and alert state, eight out of twelve mice were lightly water-restricted for at least one day before beginning imaging sessions (four out of seven of the opsin-expressing mice and four of the five GCaMP-only mice, Table 1). These mice received 10% sucrose rewards in random 2-5 second intervals throughout experiments. During experiments with optogenetic stimuli only, mice were also shown sparse noise stimuli on the screens. The stimulus consists of a black background with six white blocks, which randomly move in position every 45-450 ms. The sparse noise was also used for experiments testing the effect of visual responses to laser stimuli (Figure S5).

### Laser stimulus design

Laser stimuli were 25, 50, or 100 ms steps, except in Figure 1F, which used two cycles of a 40 Hz sinusoid. The onset and offset of the laser ramped in power in a sinusoidal shape over 1 ms. For experiments with longer stimulus durations using a sine wave laser stimulus (Figure 2C, D), the waveform was adjusted such that the trough was zero and the peak was twice the target power (such that the mean power over time matched the target power). In order to avoid unintended calcium activity from the sound of the galvanometers moving, we added a uniformly random 100-800 ms delay between the movement of the galvanometers and the laser stimulus onset. Laser power and galvo position were controlled via analog output from a NI DAQ (National Instruments USB6343). For the experiment testing low-wavelength activation of ChrimsonR by the imaging LEDs (Figure 1K), stimuli were 1-second bursts of the alternating 470 nm and 405 nm LEDs, mimicking the standard widefield imaging protocol. The LEDs were set to their maximum power output.

For simultaneous multi-target experiments (Figure 3A, B), the galvos alternated between the two targets every 12.5 ms (40 Hz) during each 2 s trial, following a half-cosine trajectory. At each target, the laser delivered a 5 ms, 1.1 mW stimulus while the galvos were stopped. In single-target control trials, the same stimuli were delivered to one target every 25 ms for 1 s.

For rotating wave generation experiments (Figure 3C, D), the galvos scanned continuously around a circle of 1.5 mm radius at a constant angular velocity, with the laser held at a constant 1.0 mW throughout the scan. Each stimulus consisted of four complete rotations of 250 ms each (a 4 Hz rotation frequency), for a total stimulus duration of one second. The scan direction was set to either clockwise or counterclockwise, randomized across trials. The inter-trial interval was 4.3 ± 0.4 s (mean ± standard deviation).

For cortex-wide mapping experiments (Figure 5; Figures S2E, S3, and S6), there were 52 laser targets spaced 1 mm apart. Briefly, the galvos steered to a random target, and the laser waited a random 15-40 ms before ramping to stimulation power. Laser duration was 25 ms (50 ms with the 594 nm laser in the electrophysiology session of Figure 5F-H and Figure S2E), and the inter-trial interval was 470 ± 145 ms (mean ± standard deviation).

### Laser and imaging LED calibrations

In order to measure laser power, we used a light meter (Thorlabs PM100D with S130C) placed in the sample plane to record power in milliwatts. We measured laser power in voltage steps across the laser’s modulation range (0-5 V). We converted analog modulation voltages to powers by linear interpolation between these readings above the lasing threshold. To compute laser intensity (power per area), we measured the beam diameter using a mirror positioned at the sample plane. The beam power, when reflected by this mirror, is high enough that the small portion reflected by the 580 nm longpass dichroic is detectable on the camera. During *in vivo* imaging, the skull preparation does not reflect enough laser power to be detected. We computed the LED intensity for blue and violet imaging using the area of the photodiode sensor (Thorlabs S130C), which has a diameter of 9.5 mm (area of 70.8 mm^2^).

### Widefield data post-processing

#### Hemodynamic correction and SVD

Non-neuronal signals arising from hemodynamic changes were removed by subtracting the violet-light evoked signals from the blue-light evoked signals with linear regression, as previously described in (Zatka-Haas et al., 2021; Ye et al., 2026). To store and process the data, we compressed the widefield data (D) into spatial components (U) and temporal components (S*V) with singular value decomposition in the form D=USV^T^. We used the top 50 singular vectors, which accounted for 95.9 ± 0.8% (mean ± SEM, n=12 subjects) of total variance before compression.

#### Registration

In each session, we located bregma on the mean widefield image and aligned to it the dorsal cortex outline of the Allen Common Coordinate Framework (Wang et al., 2020). For the calcium activity timecourses in Figure 1L and Figure 2C, D, we averaged across a 1.7 x 1.7 mm (100 x 100 pixels) ROI centered on the most suppressed pixel. In Figure 1G, H, the ROI was a 0.87 x 0.87 mm (50 x 50 pixels) square over the probe. The timecourses in Figure 1J, Figure 2B, and Figure 3B were from single pixels.

#### Deconvolution

To infer the timecourse of population activity from the widefield measurements, we estimated a deconvolution kernel using sessions with simultaneous widefield imaging and Neuropixels recording (n=7 sessions from 4 tetO-GCaMP8s subjects). We fit the kernel on at least 5 min per session of spontaneous activity outside stimulus responses. For each session, we summed the spikes of cortical units firing above 2 spikes/s (median 308 ± 51 units per session, MAD) into a population rate at the widefield frame rate (35 Hz after hemodynamic correction). We took dF/F from the pixel near the probe entry with the largest cross-validated spike-triggered response, and included only sessions in which this response exceeded a circular-shift null control for slow fluctuations. We used ridge regression to predict the z-scored population rate from the z-scored calcium timecourse at 40 frame lags (-571 to +543 ms). The ridge penalty was chosen by leave-one-subject-out cross-validation (α≈3.2 × 10³). We weighted each frame by the inverse of the subject’s total frame count, such that subjects with different recording times contributed to the model equally. The fitted weights form the deconvolution kernel (Figure S4A). Deconvolved calcium activity was z-scored over each session.

### Electrophysiology experiments

Recordings in Figure 1 were made with four-shank Neuropixels 2.0 probes (Steinmetz et al., 2021). All six recordings were in cortex. Recordings in Figure 4 were also made with four-shank Neuropixels 2.0 probes, and the thalamic recording in Figure S6 was made with a Neuropixels 1.0 probe (Jun et al., 2017). On or before the first day of recording, a 2-3 mm diameter craniotomy was prepared over the recording target under anesthesia. Craniotomies were protected with transparent dura-gel (Dow Corning 3-4680 Silicone Gel), with a 3-D printed protective cap secured above the implant well. After at least two hours of recovery, mice were head-fixed in the electrophysiology rig. We used internal referencing for all recordings, inserting the probe directly through the dura-gel without a saline bath. The probe was inserted at a 45-55° angle to accommodate the working range of the objective (7.5 cm). We used SpikeGLX for data collection and Kilosort 4 (Pachitariu et al., 2024) via SpikeInterface (Buccino et al., 2020) for spike sorting. For multi-shank probes, shanks were sorted separately.

#### Artifact removal

Although light artifacts resulting from laser illumination were reduced with a ramped stimulus, we further minimized artifacts in recordings with ramped square-wave stimuli by subtracting the laser artifact from the high-pass filtered voltage (300 Hz) before spike sorting. At each laser onset and offset, we estimated the artifact as the mean signal across stimuli at the same laser target and power. We subtracted the least-squares fit of the aligned estimate from the recording. Samples that saturated the amplifier were set to zero. Where subtraction was not applied, or where the signal saturated at laser onsets and offsets, we discarded spikes around every onset and offset. We also excluded clusters in which more than 10% of spikes were time-locked to laser onsets and offsets (2% for clusters with narrow, artifact-like waveforms). This rejected 322 of 472 assessed clusters in the thalamic recording and 0 of 879 in the cortical recording of Figure 5F-H. For recordings in Figure 4, units passed quality control with a firing rate of at least 0.1 spikes/s, an amplitude of at least 50 μV, a sliding refractory period test (at least 70% confidence of under 10% contamination), and a noise cutoff (International Brain Laboratory et al., 2025b). Units of at least 75 μV that failed only the refractory period test also passed if no two of their spikes were within 1.5 ms. We also applied the artifact-cluster rejection described above. Spikes were binned at 10 ms. We excluded units with an overall firing rate below 0.1 spikes/s (486 of 9242 units over 18 recordings).

### Widefield analysis

#### Stability of inhibition over time

To test whether responses declined in the weeks after injection (Figure 2A), we measured the laser-evoked widefield response in repeated sessions in each subject. The response was the trial-averaged dF/F 114 ms after laser onset relative to the 114 ms before onset. We compared sessions at one laser power per subject (0.18 mW for C3, 0.50 mW for C2 and C4), interpolating between tested powers. We regressed each subject’s response on weeks from injection (ordinary least squares, two-sided t-test on the slope).

#### Duration and spatial extent of inhibition in widefield

We computed the duration of significant inhibition (Figure 2C, D) from the deconvolved ROI fluorescence averaged across trials. The threshold was 2 s.d. below the pre-stimulus baseline mean (1000 ms to 114 ms before onset). Duration was the time from stimulus onset until fluorescence returned above threshold. To measure the spatial extent of inhibition (Figure 2E-F), we computed a trial-averaged dF/F map for each laser power, where F was the fluorescence 114 ms after laser onset and F_0_ was the mean fluorescence over the 150 ms before onset. We restricted each map to dorsal cortex. The inhibited area was defined as all cortical pixels with dF/F below -2%, and pixel counts were converted to mm² using the measured resolution (17.3 μm/pixel; Figure S1). To quantify how the inhibited area scaled with laser power, we computed Spearman’s ρ between power and area for each session. We compared the median ρ across sessions with a null distribution obtained by shuffling power labels within each session (10,000 permutations, two-sided).

#### Latency and consistency of the widefield response

To measure the latency of the widefield response (Figure S3A), we averaged dF/F within a circular ROI of 0.25 mm radius centered on each target’s widefield response. To sample the response more finely than the 35 Hz frame rate of each channel, we pooled frames across trials by their time relative to laser onset (each frame timestamped at the end of its exposure). Response onset was the first sustained crossing of 2 s.d. below the baseline (150 ms before onset). Half-maximum time was the first sustained crossing of half the mean response from 60 to 120 ms after onset. We report medians across sessions.

To test whether the response time course was consistent across laser targets (Figure S3B), we compared the responses of all targets after normalizing each to its amplitude. We measured each response at the highest power in the same ROI. We excluded targets with less than 90% of the maximum laser transmission (Figure S1D) or a response amplitude below 20% of their session’s median. The half-maximum region (Figure S3C) was the region of each target’s evoked map at or below half its minimum.

#### Visual responses to the stimulation laser

To test whether the stimulation laser evoked visual responses, we imaged GCaMP-only control subjects while stimulating anterior targets near the eye (Subjects G1, G2, and G5) or medial and posterior targets (Subjects G3 and G4; Figure S5). We averaged fluorescence over primary visual cortex (VISp) in both hemispheres. For each subject, we averaged the baseline-subtracted response to every stimulus at the target, across all powers. Laser stimuli less than 0.5 s apart were treated as one trial (Subject G5 received bursts of four 20 ms laser stimuli 25 ms apart; other subjects received single 100 ms laser stimuli). To test this average against chance, we computed the same average at an equal number of random times in stimulus-free periods, 1000 times, and took p as the fraction of these whose peak 50-350 ms after onset reached the observed peak. Example 30 s stretches were chosen automatically as the stretch with the most stimuli at the target and the start of the longest stimulus-free period; for Subject G5, both stretches were chosen by hand.

#### Rotating traveling waves

To visualize the suppression evoked by the rotating stimulus (Figure 3C, D), we averaged widefield activity across rotation cycles and trials, aligned to the laser’s position in the cycle. For Figure 3C, we divided the 250 ms cycle into 12 phase bins and subtracted the mean over all bins from each bin’s map. In each bin, we outlined the region around the strongest suppression at or above 70% of its maximum. For Figure 3D, we computed the phase of activity at each pixel by bandpass filtering from 2 to 8 Hz and applying a Hilbert transform (Ye et al., 2026).

#### Correlational coupling

To measure correlations across cortex (Figure 5A, C), we averaged deconvolved widefield activity in 0.17 x 0.17 mm ROIs on a 0.5 mm grid spanning the dorsal cortex. We computed the Pearson correlation between every pair of ROIs from spontaneous activity in each session (n=101 sessions from n=25 tetO-GCaMP8s subjects), then averaged the correlations across sessions.

#### Causal coupling

To compare spontaneous and evoked coupling between hemispheres (Figure 5D, E), we used a model fit on spontaneous activity to predict laser-evoked activity (n=8 sessions from n=2 subjects). We predicted each target ROI from each contralateral ROI with a one-predictor ridge regression on deconvolved activity, with the penalty chosen by 5-fold cross-validation within the training frames. We trained each model on the first half of the session’s spontaneous frames, tested it on the second half, and applied it to the evoked change at each laser target. The evoked change was the mean activity in the two frames after laser onset (0 to 57 ms) minus the mean over frames 3 to 9 before onset. We computed R² across held-out frames and across targets. We did not clip R². Figure 5D (left and middle) shows these fits for one example target. All summary statistics, including Figure 5E, use the fit from the homotopic ROI at the mirror position (-ML, AP). We grouped targets by distance from the midline (|ML| ≤ 1 mm and |ML| ≥ 2 mm). We report medians over all session-target pairs and over targets at |ML| ≥ 2 mm.

#### Correlational and causal networks

To compare the two networks at equal density (Figure 5C), we drew each target’s 20 strongest edges to ROIs in each network (for visualization). We ranked correlational edges by mean spontaneous correlation and causal edges by mean evoked decrease across stimulation sessions.

### Electrophysiology analysis

#### Identifying enhanced and suppressed units

To classify units, we compared each unit’s firing rate in the 100 ms before laser onset with its rate in a response window after onset (paired t-test across trials). We used trials at the highest laser power at the target nearest the probe. The response window was matched to the stimulus duration, with a 50 ms minimum (50-100 ms across sessions). Units with p < 0.05 were classified as Enhanced or Suppressed according to the sign of the firing-rate change (response - baseline); units with p ≥ 0.05 were classified as non-significant. To estimate the false-positive rate of this classification, we applied the same test to the two 50 ms halves of the pre-stimulus baseline. In an example session, 1.4% of units were classified as enhanced and 0.4% were classified as suppressed.

#### Raster ordering

To order units in the rasters of Figure 4C, we used Rastermap (Stringer et al., 2025). We fit Rastermap on each session’s whole recording, with spike counts in 50 ms bins. We used 25 clusters and a locality of 0.5.

#### Recovery from suppression

To quantify the time to recovery from suppression (Figure 1G; Figure S2B), we measured the latency from laser offset to half-recovery of the summed firing rate of suppressed units at each laser power. We obtained 95% confidence intervals by resampling trials.

### Enhanced and suppressed area of effect in electrophysiology

To measure the spatial extent of enhancement and suppression (Figure 1F), we stimulated a 7 x 7 grid of laser targets spaced about 330 μm apart (one session, Subject C5). We classified units at the grid’s center target as described above. Each unit’s map was its cross-validated mean change in firing rate at every target. We report the median across units of each unit’s half-maximum diameter.

### Widefield/electrophysiology coupling analysis

#### Spontaneous widefield correlation maps

We quantified each unit’s coupling to widefield cortical activity during spontaneous epochs (periods without optogenetic stimulation; ∼30 min total). Widefield activity was averaged within a 20 x 20 px (0.35 x 0.35 mm) ROI at each cortical location to yield one widefield timeseries per location. Each unit’s spike train was binned at the widefield framerate and, together with each location’s deconvolved widefield timeseries, z-scored across time. The correlation map was defined as the zero-lag Pearson correlation between the unit’s binned firing rate and the widefield activity at each location. For the per-unit maps, locations were the 52 photostimulation targets; for the population summary, correlations were computed at full pixel resolution. Maps were maximum-normalized for display.

#### Spike-triggered average maps

We computed spike-triggered average maps (SpAMs) as in (Clancy et al., 2019): the zero-lag partial correlation between a unit’s spike count in each widefield frame and the widefield activity at each location, with respect to the mean activity across cortex. Unlike Clancy et al., we used deconvolved, hemodynamically corrected activity from spontaneous periods and did not mask non-significant locations.

#### Cortical grid stimulation analysis

Each unit’s causal map (Figure 5G, H) was the first singular vector of the baseline-subtracted responses at the highest laser power (laser targets × time, 0 to 50 ms after onset). The unit’s response time course was the sum of responses across targets weighted by the first singular vector. A unit’s footprint was the set of targets with at least 70% of the peak absolute map value. To identify units with a detectable footprint, we randomly split the trials at each target into halves, defined the footprint in one half, and compared the other half’s mean absolute map value at footprint targets with that at the remaining targets, averaged over 20 splits and both directions. We compared this statistic with its distribution after shuffling trials across targets (10,000 shuffles). A unit had a detectable footprint if p < 0.05 after Benjamini-Hochberg correction across units.

#### Population maps

Each panel includes all units passing quality control. For each included unit and map type, the map was smoothed and thresholded at 70% of its peak, and regions smaller than 0.25 mm^2^ were removed.

## Supplemental information

**Figure S1.**
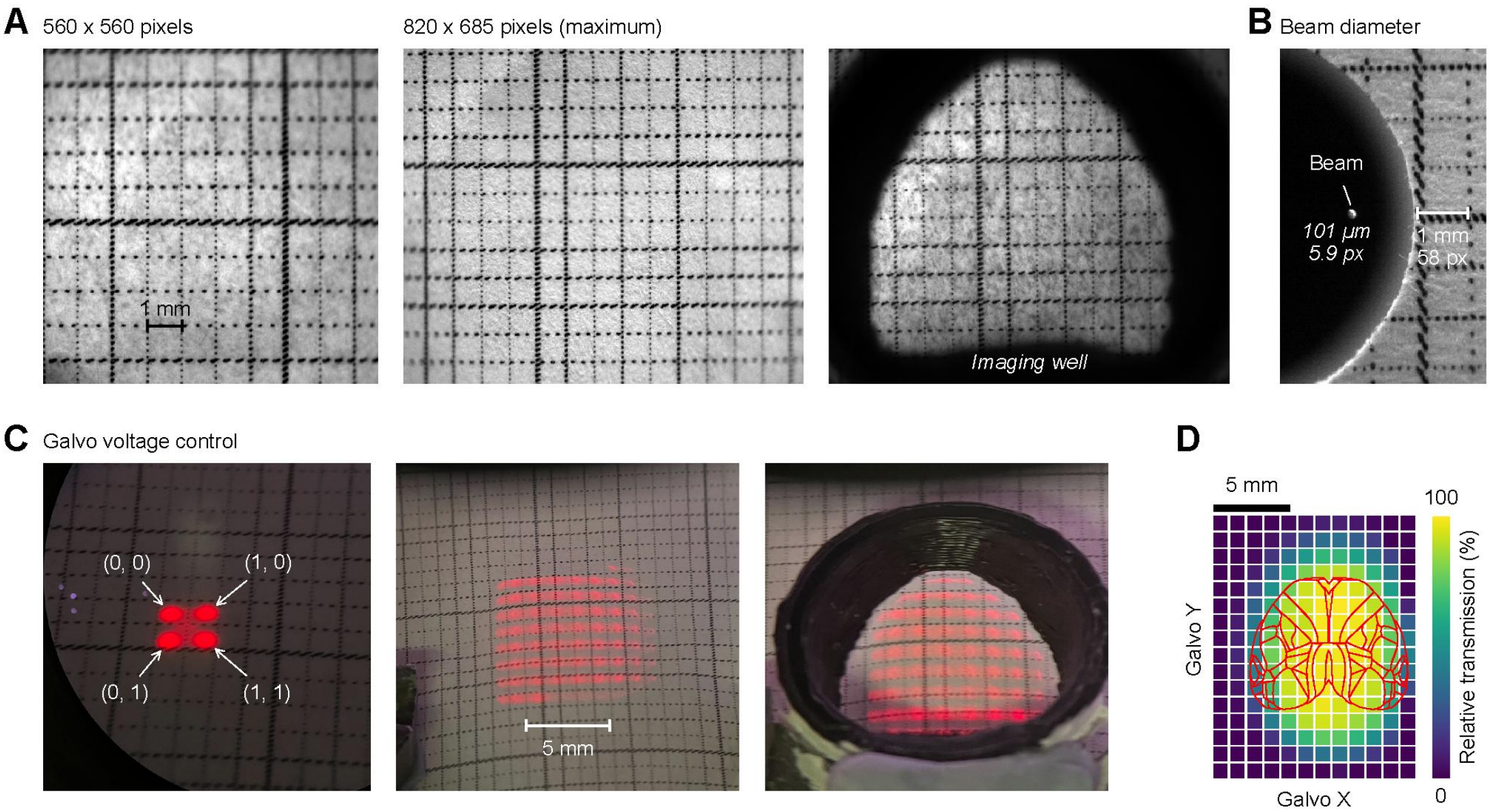
Spatial calibration of imaging field of view and galvo-directed laser targeting. **A.** Frames captured by widefield microscope with graph paper placed in the field of view. Each square is 1 x 1 mm. Left, 560 x 560 px FOV (after 3×3 binning) as used in experiments. Middle, maximum FOV size (820 x 685 px) after 3×3 binning; camera sensor is 2464 x 2056 px. Right, field of view with implant well. **B.** Diameter (full width at half maximum) of the laser beam via mirror placed at sample plane. Each pixel is 17.3 µm. **C.** Distance of galvo-directed laser movement with analog voltage control. Each square is 1 x 1 mm. Left, coordinates indicate (X, Y) galvo position in volts. Middle, working range of galvo-directed laser movement. X and Y galvo targets span -2 to 5 V in 1 V steps. Right, range of movement with implant well. **D.** Spatial profile of laser transmission (relative to maximum) as a function of galvo position. Reduced transmission is caused by eclipsing of the beam at the edges of optical components. Laser intensity is corrected in software to provide the desired intensity at all cortical sites.

**Figure S2.**
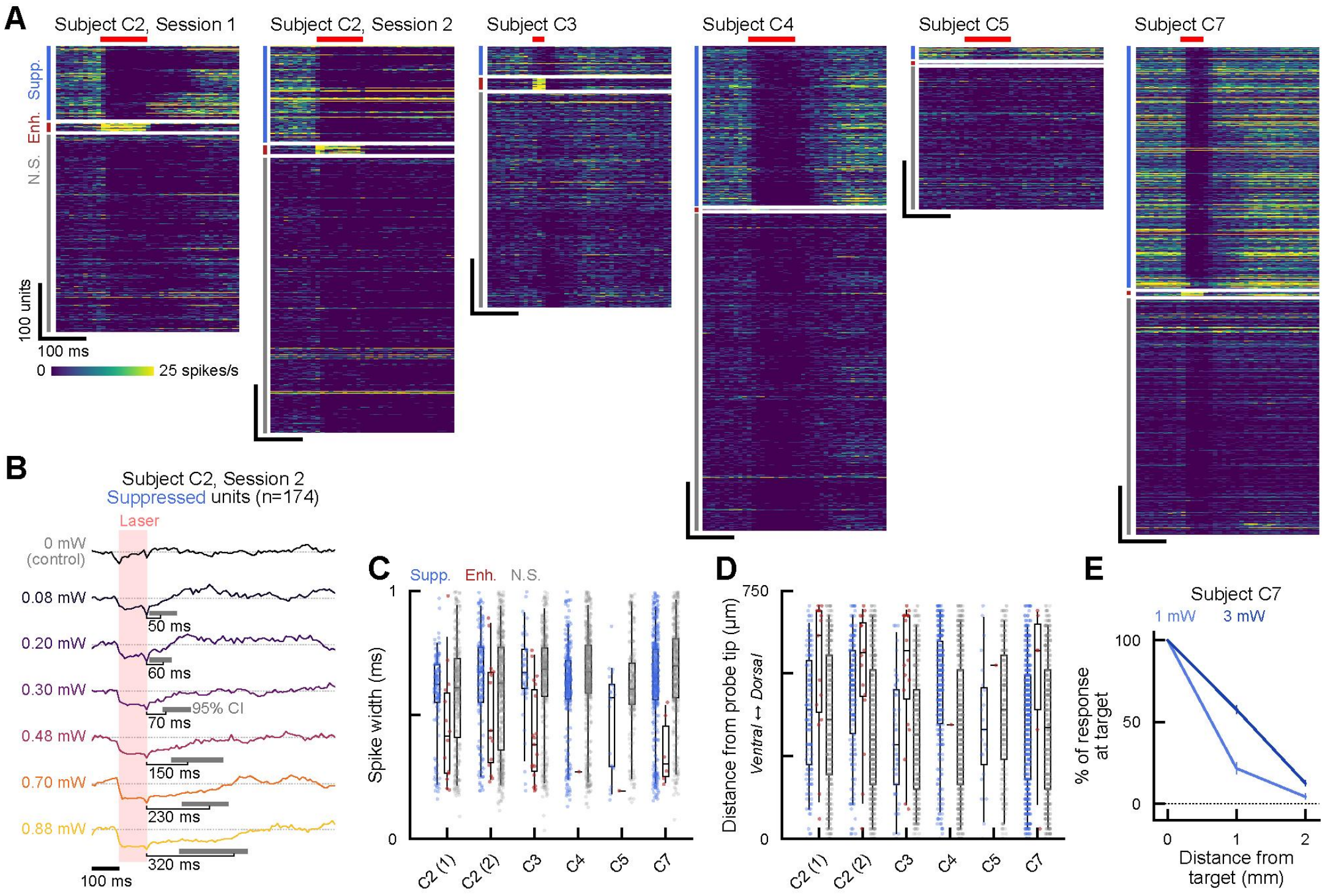
Electrophysiological responses to laser stimulation across sessions and cortical depth. **A.** Heatmap of binned spikes relative to laser stimulus for six sessions across five subjects. Units are categorized by significance and direction of laser response (paired t-test between pre- and post-stimulus spike counts, p<0.05 per unit): enhanced (red), suppressed (blue), and non-significant (gray). **B.** Summed firing rate of suppressed units (n=174) relative to baseline at each laser power (Subject C2, session 2; 10 ms bins). Dotted lines indicate each trace’s baseline (mean from 100 to 50 ms before onset); red shading indicates laser stimulus. Brackets indicate half-recovery time; gray bars indicate 95% CI over trial resamples. **C.** Spike width (trough to peak of the mean waveform) of n=3407 units, colored by response category. Boxes indicate quartiles and median; whiskers indicate 5th to 95th percentiles. Units with no waveform peak within 1 ms of the trough are not plotted (276 of 3683 units). **D.** Unit distance from probe tip. Units are colored by response category. **E.** Response of suppressed units 1 and 2 mm from the laser target nearest the probe, as a percentage of the response at that target, at 1 mW (light blue, n=178 units) and 3 mW (dark blue, n=288 units; Subject C7). Error bars indicate 95% CI over units.

**Figure S3.**
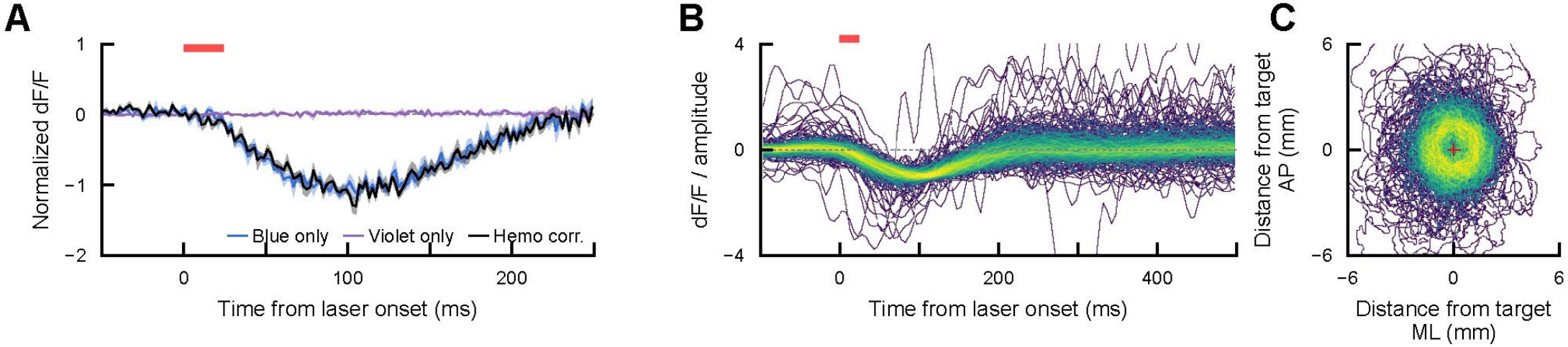
The widefield response to photostimulation has the same time course across cortex. A. Response to laser onset at the laser target, for blue light only, violet light only, and the hemodynamically corrected signal (Hemo corr.). Mean ± s.e.m. across sessions (n=18 sessions, 3 subjects; 638 nm, 25 ms stimuli at each session’s highest power). Within each session, the corrected signal is normalized to its own mean 60 to 120 ms after onset, and blue and violet to the blue signal’s. Bar, laser stimulus. B. Corrected signal at each laser target, scaled to its own amplitude and colored by local density (n=419 targets across 14 sessions, 3 subjects). C. Half-maximum outline of the evoked map (50 to 200 ms after onset) at each target in B, centered on the target and colored by local density (median area 6.6 mm², IQR 4.1-9.5 mm²).

**Figure S4.**
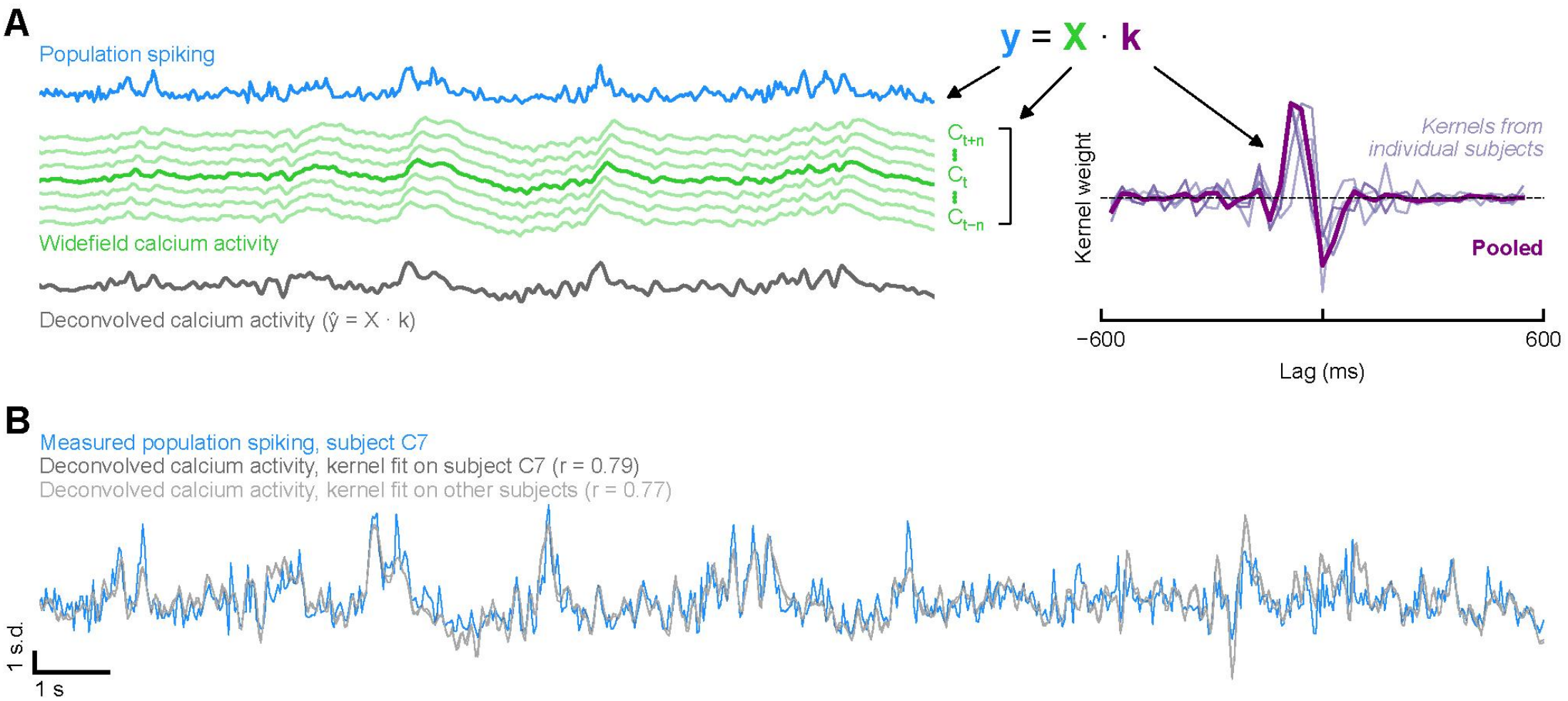
Fitting and across-subject generalization of widefield-to-spiking deconvolution kernel. **A.** Schematic of deconvolution kernel fitting. A linear regression predicts measured population spiking (y, blue) from time-lagged copies of the simultaneously recorded widefield calcium signal (design matrix X, green). The dark green trace (C_t_) is the unshifted signal; light green traces are copies shifted by lag, from C_t-n_ to C_t+n_. The fitted weights (k, purple) form the deconvolution kernel, plotted on the right as a function of lag. Thin lines indicate kernels from individual subjects; the thick line indicates pooled kernel fit across all four subjects and used throughout analyses. Calcium and spiking were recorded at the same cortical site with simultaneous widefield imaging and Neuropixels electrophysiology. **B.** Generalization across subjects. Measured population spiking in subject C7 (blue) overlaid with deconvolved activity, using a kernel fit to subject C7’s own data (dark gray) and a kernel fit to the other three subjects (light gray). All traces are from data not used to fit either kernel, and are z-scored within the window shown. Across subjects, the kernel fit to the other subjects explained a median 93% (range 76-98%) of the spiking variance explained by each subject’s own kernel.

**Figure S5.**
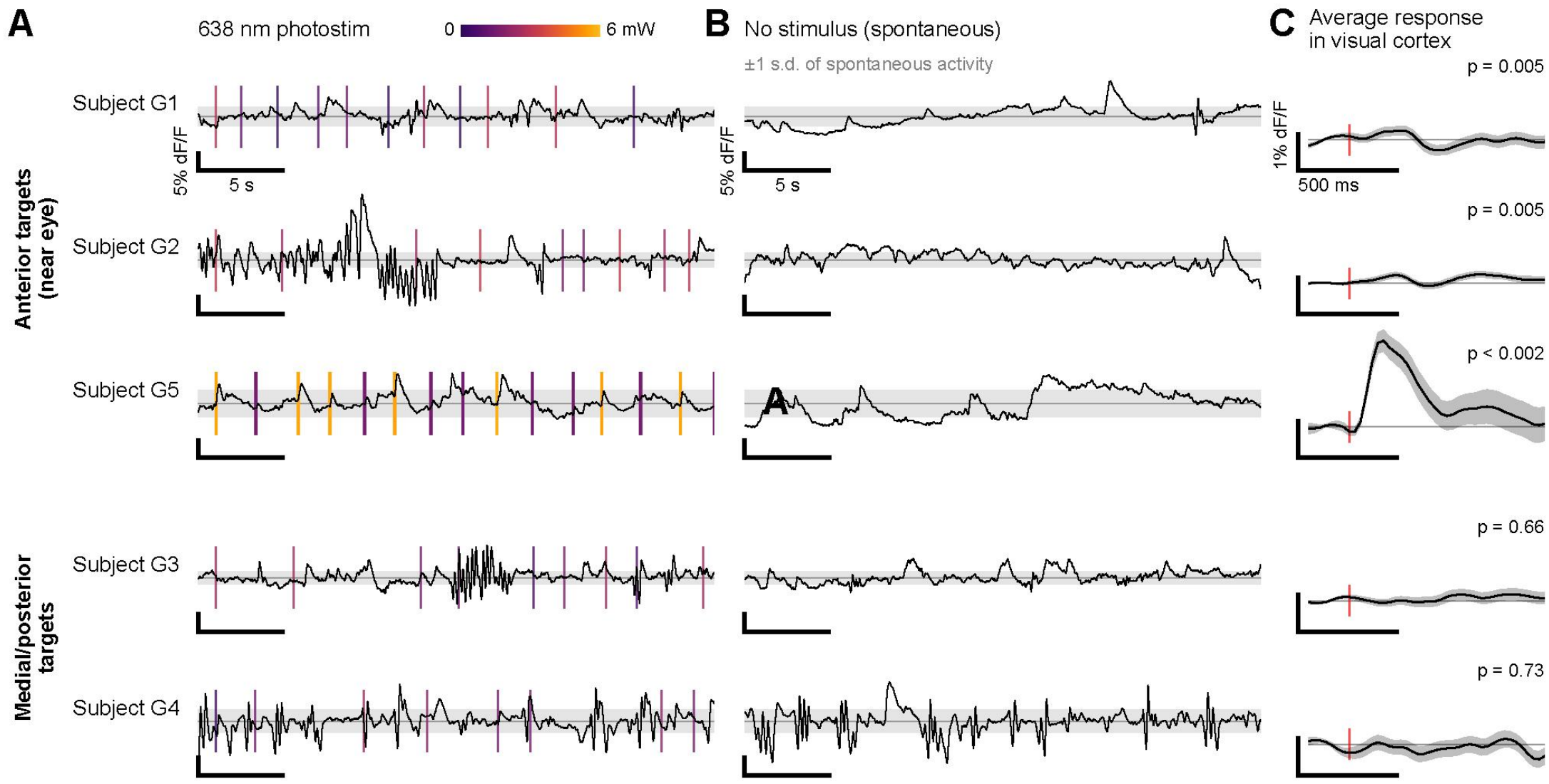
Visual cortex fluorescence during red-laser photostimulation and during spontaneous activity in GCaMP-only control mice, related to Figure 1. **A.** Primary visual cortex dF/F (averaged over both hemispheres) during 638 nm photostimulation, in control subjects (expressing GCaMP but no opsin) with anterior laser targets near the eye (Subjects G1, G2, and G5; top) or medial or posterior laser targets (Subjects G3 and G4; bottom). Bars (colored by power) indicate laser stimuli. Gray bands indicate ±1 s.d. of spontaneous activity. **B.** As in A, during a stimulus-free period in each session. **C.** Mean response in V1 (n=280, 495, 25, 400, and 400 trials, top to bottom); shaded regions indicate s.e.m. across trials; p, permutation test against averages at random stimulus-free times (see Methods).

**Figure S6.**
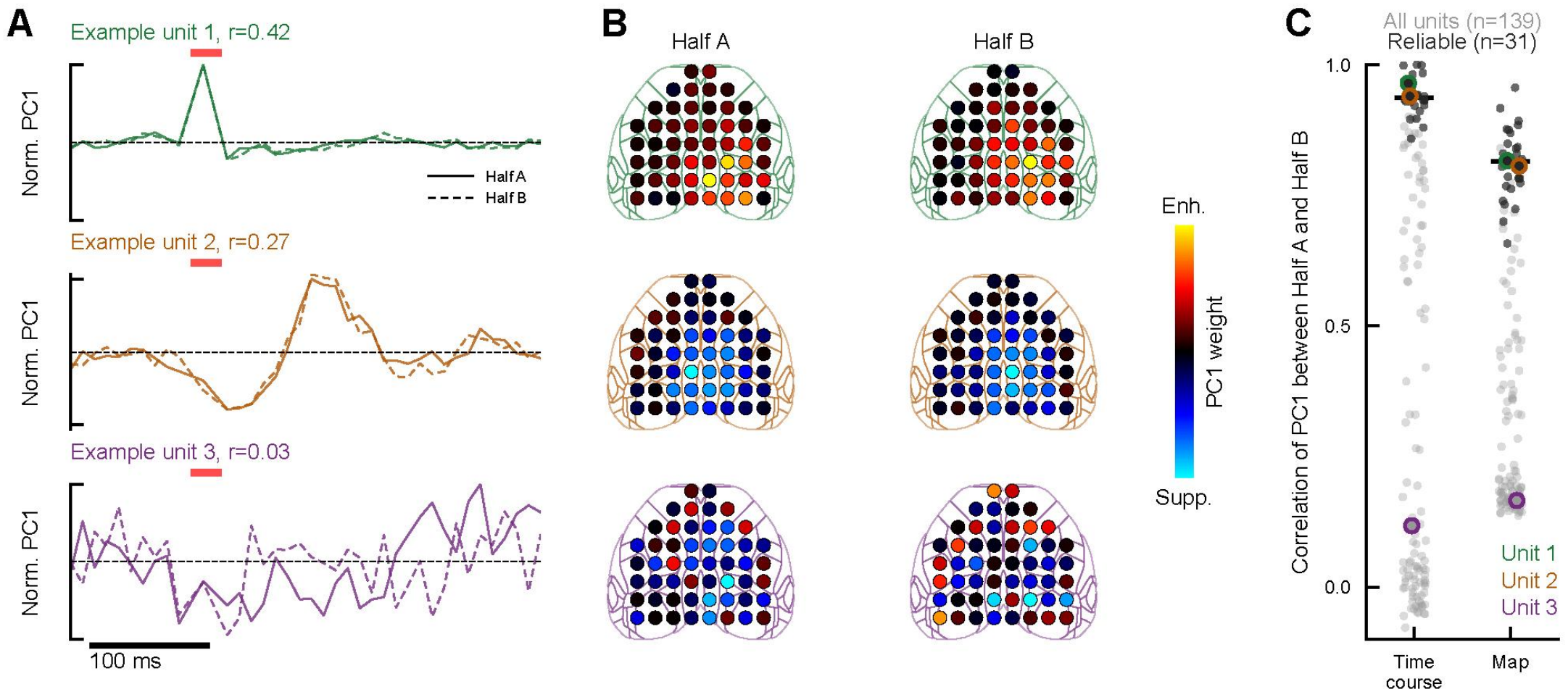
Reliability of grid stimulation principal component analysis. **A.** Time course of the first principal component (PC1) of three example thalamic units’ trial-averaged responses across the 52 laser targets, fit separately to two random halves of trials (half A, solid; half B, dashed) and scaled to half A’s peak. r indicates the Pearson correlation between the two halves’ trial-averaged responses. Red bar indicates laser stimulus. **B.** PC1 weight at each laser target for each half of trials, for units in A, signed by the direction of the response (red, enhanced; blue, suppressed). **C.** Correlation of PC1 between Half A and Half B for each unit’s time course and map (n=139 thalamic units passing the rate criterion, light gray). Dark gray indicates n=31 units with half-half correlation greater than 0.2. Each point is one unit, averaged over 50 random splits. Lines indicate medians over those units. Colored points indicate example units in A and B.

